# Decision criterion coding in rat medial frontal cortex links reward and punishment history to perceptual choice

**DOI:** 10.64898/2026.12.22.776047

**Authors:** Vanya V. Stoilova Eckert, Christina Koß, Frank Jäkel, Maik C. Stüttgen

## Abstract

Adaptive perceptual decisions require combining sensory evidence with knowledge about the rewarding and aversive outcomes of available choices. How animals adapt to unsignaled changes in stimulus-response-outcome contingencies remains incompletely understood, especially for negative outcomes. To address this issue, we trained rats on a two-choice auditory discrimination task with changing reward and punishment contingencies. Rats adapted continuously by biasing their choices towards more profitable response ports while maintaining perceptual discrimination. Punishment selectively biased responses away from the punished port, slowed movements towards it, and increased response omissions, all in an intensity-dependent manner.

Electrophysiological recordings showed that pre-stimulus activity in medial frontal cortex (MFC) tracked the evolving decision criterion underlying the animals’ adaptive response bias. MFC activity also reflected current and previous choices and trial outcomes, but not the sensory stimuli themselves. Pharmacological inactivation of MFC reduced discrimination performance and attenuated punishment-induced criterion shifts, whereas reward-induced shifts were preserved. A signal detection theory-based model of criterion learning captured these effects by assuming a noisy criterion representation, which impairs both response selection and criterion learning, together with reduced learning from punishment. Together, these findings suggest that MFC contributes to adaptive perceptual choice by representing the current decision criterion, which links recent outcomes to subsequent decisions, and that it is particularly important for incorporating punishment history into ongoing criterion adjustment.

**Significance statement:** Adaptive perceptual decision-making requires combining uncertain sensory evidence with information about the positive and negative consequences of previous choices. Here, we show how the rat medial frontal cortex (MFC) contributes to this process. Single-neuron recordings revealed strong choice-related activity and a subset of neurons whose pre-stimulus firing tracked the evolving response bias. Pharmacological inactivation reduced perceptual discrimination performance and attenuated adaptation to punishment. A signal detection theory-based model links MFC inactivation effects to impaired coding of a decision criterion and reduced punishment-dependent criterion updating. Together, these findings identify MFC as an important component of flexible perceptual decision-making under changing reward and punishment contingencies.

## Introduction

In complex natural environments, perceptual decisions are rarely based on sensory evidence alone. Animals must infer the appropriate action from uncertain sensory information and also evaluate its likely consequences. These consequences can be both positive and negative: an incorrect choice may forgo reward, incur costs, or both. Because contingencies change over time, animals must also continuously adapt to recent experience.

An important brain region for behavioral adaptation in response to changing circumstances is the medial frontal cortex (MFC; Euston et al., 2012; Anastasiades and Carter, 2021; Le Merre et al., 2021; Howland et al., 2022; Okazawa and Kiani, 2023). MFC is implicated in several forms of adaptive control, such as goal-directed behavior (Turner and Parkes, 2020) and flexible stimulus-response mapping (Le Merre et al., 2021). More specifically, MFC neurons encode information required for adaptive behavior, including action-selection rules (Rodgers and DeWeese, 2014; Bissonette and Roesch, 2015), learning stage (Durstewitz et al., 2010), as well as contextual information such as reinforcement schedule (Caracheo et al., 2018; Russo et al., 2021) and the present environment (Hyman et al., 2012). MFC activity often predicts forthcoming changes in behavioral strategy before they are expressed, suggesting a role in accumulating information for future action selection (Powell and Redish, 2016). Consistent with a role in adapting behavior based on recent outcomes, MFC inactivation disrupts post-error behavioral adjustment (Narayanan and Laubach, 2008) and alters learning from recent rewards and negative feedback during probabilistic reversal learning (Dalton et al., 2016).

Most previous work on MFC has focused on reward-guided behavior, whereas far less is known about how rewarding and punishing outcomes are integrated to adjust responses (Jean-Richard-dit-Bressel et al., 2024). In animal learning theory, (positive) punishment is the presentation of an aversive event immediately after an operant response, which makes that response less likely in the future. This contrasts with other paradigms involving aversive stimuli, such as Pavlovian fear conditioning (where the presentation of the foot shock is independent of the animal’s actions) or active avoidance (in which an action may terminate or prevent aversive stimulation, i.e., negative reinforcement). These are three inherently distinct situations (Lerman and Vorndran, 2002), and subjects behave differently depending on whether shocks can be avoided or not (Seligman, 1972; Varela et al., 2012).^1^

Although recent studies indicate that MFC contributes to flexible choice adaptation when actions carry a risk of punishment (St. Onge and Floresco, 2010; Park and Moghaddam, 2017; Jean-Richard-Dit-Bressel et al., 2018; Orsini et al., 2018; Jacobs and Moghaddam, 2020), it remains unclear whether and how MFC integrates previous rewarding and punishing outcomes for adaptive decision-making (Gregory et al., 2026).

A useful framework for studying such adaptation is signal detection theory (SDT; Green and Swets, 1988)). SDT separates two aspects of a perceptual decision: sensitivity (d’), which reflects how well two stimuli can be discriminated, and the decision criterion (c), which determines how strongly the observer is biased towards one response independently of the stimulus. Changes in reward or punishment can shift the criterion without affecting sensitivity, making the criterion a natural candidate for a variable that combines the positive and negative consequences of the two responses into a single quantity. Whether MFC represents such a criterion, and how it contributes to updating it after rewards and punishments, is the question we address here. We trained rats on a two-choice auditory discrimination task with changing reward and punishment contingencies. We combined behavior analysis with extracellular unit recordings, reversible pharmacological inactivation, and computational modeling to dissociate adaptive changes in response bias from changes in perceptual sensitivity and to identify how reward and punishment histories are integrated in MFC. We find that MFC neuronal activity reflects current and previous choices, as well as the evolving response bias, but not stimulus identity. MFC inactivation selectively impairs behavioral adaptation to punishing but not rewarding consequences. Computational modeling suggests that the inactivation effects arise from a noisy representation of the decision criterion, which impairs both response selection and criterion adjustment, together with a reduced influence of punishment on criterion updating.

## Methods

### Subjects

Data were obtained from 13 male Long-Evans rats (Janvier Labs or Charles River), aged approximately eight weeks at the beginning of behavioral training. Three rats served in Experiment 1 (behavior), six rats in Experiment 2 (electrophysiology), and another four rats in Experiment 3 (pharmacology). Animals were group-housed until implantation surgery and kept in individual cages thereafter. Cages were placed in an airflow cabinet which maintained constant temperature and humidity under a reversed light-dark cycle (lights off from 8 am to 8 pm). Rats had ad-libitum access to food; on weekdays, access to water was restricted to behavioral sessions. Body weight and water intake were measured daily. Over months of water restriction on weekdays, all rats maintained good health and continuously gained weight until the end of the experiments. All procedures were carried out in accordance with directive 2010/63/EU of the European Parliament and were approved by the local authorities (Landesuntersuchungsamt Rheinland-Pfalz, Az. G-14-1-069).

### Apparatus and stimuli

Behavioral testing was conducted in standard operant chambers (Med Associates, USA) placed in sound-attenuating cubicles. Each chamber was equipped with three nose ports (Lafayette Instruments, USA) mounted on the front wall. Each nose port was equipped with an infrared beam to detect nose entry and contained wells for fluid delivery. The chamber featured a stainless-steel grid floor which was connected to a shocker-scrambler module (Med Associates) for the delivery of foot shock punishment. Shock intensity was systematically varied in Experiment 1 from 0.22 to 0.3 mA and adjusted for each animal in the other experiments, such that foot shocks did not result in overall response suppression (Appel, 1961; Storms et al., 1962). Animal behavior was constantly monitored via a webcam attached to the ceiling of the chamber.

Auditory stimuli were computer-generated 70-ms bursts of bandpass-filtered white noise with center frequencies of either 4096 or 16384 Hz for stimulus (S) 1 and stimulus 2, respectively (sampling rate 200 kHz). Sound pressure was calibrated to 70 dB SPL RMS with a sensitive quarter-inch microphone (Microtech Gefell, Germany). The stimuli differed in the width of the passbands around their center frequencies. Initial behavioral training was conducted with easily discriminable stimuli with bandwidths of 0.4 octaves. Bandwidths were gradually increased over the course of training for both sounds until the animals reached a stable discrimination performance of about 85% correct responses without signs of further improvement (final bandwidths ∼2.5 octaves). Auditory stimuli were presented through a loudspeaker attached to the ceiling of the cubicle. A second speaker was mounted to the back wall of the chamber and served to deliver auditory feedback for premature withdrawals from the center port (see below). All experimental hardware was controlled via a Power1401-3 data acquisition interface running custom Spike2 scripts (Cambridge Electronic Design, UK).

### Procedure

All rats were trained on a sound-cued single-interval forced choice (SIFC) discrimination task (Jaramillo and Zador, 2014; Stoilova et al., 2020) with water as positive reinforcer. The basic design of the task is outlined in Figure 1AB. The rat could initiate a trial by inserting its nose into the center port of the chamber, which triggered a 400 ms pre-stimulus epoch during which the animal was required to keep its nose inside the port. Subsequently, one of two sounds (S1 or S2) was presented (in pseudorandom sequence and with equal probability), directing the animals to enter either the right or the left choice port (R1 and R2, respectively). Animals had to maintain nose poking throughout the 70 ms of stimulus presentation and for another 50 ms after stimulus offset. If animals retreated from the port prematurely, a distinct feedback sound was presented, and the trial was aborted and counted as a premature withdrawal. Aborted trials were not repeated and excluded from analysis. If animals withdrew from the center port at least 50 ms after stimulus offset, they had 4 s to enter either of the two lateral choice ports. Entering the choice port was followed by outcome delivery after a 0.5-s delay. Correct responses were intermittently rewarded with water (30 µl) on a probabilistic schedule (see below); incorrect responses were either followed by one second of timeout or a 1-s foot shock, depending on the contingencies in effect (see below).

**Figure 1.**
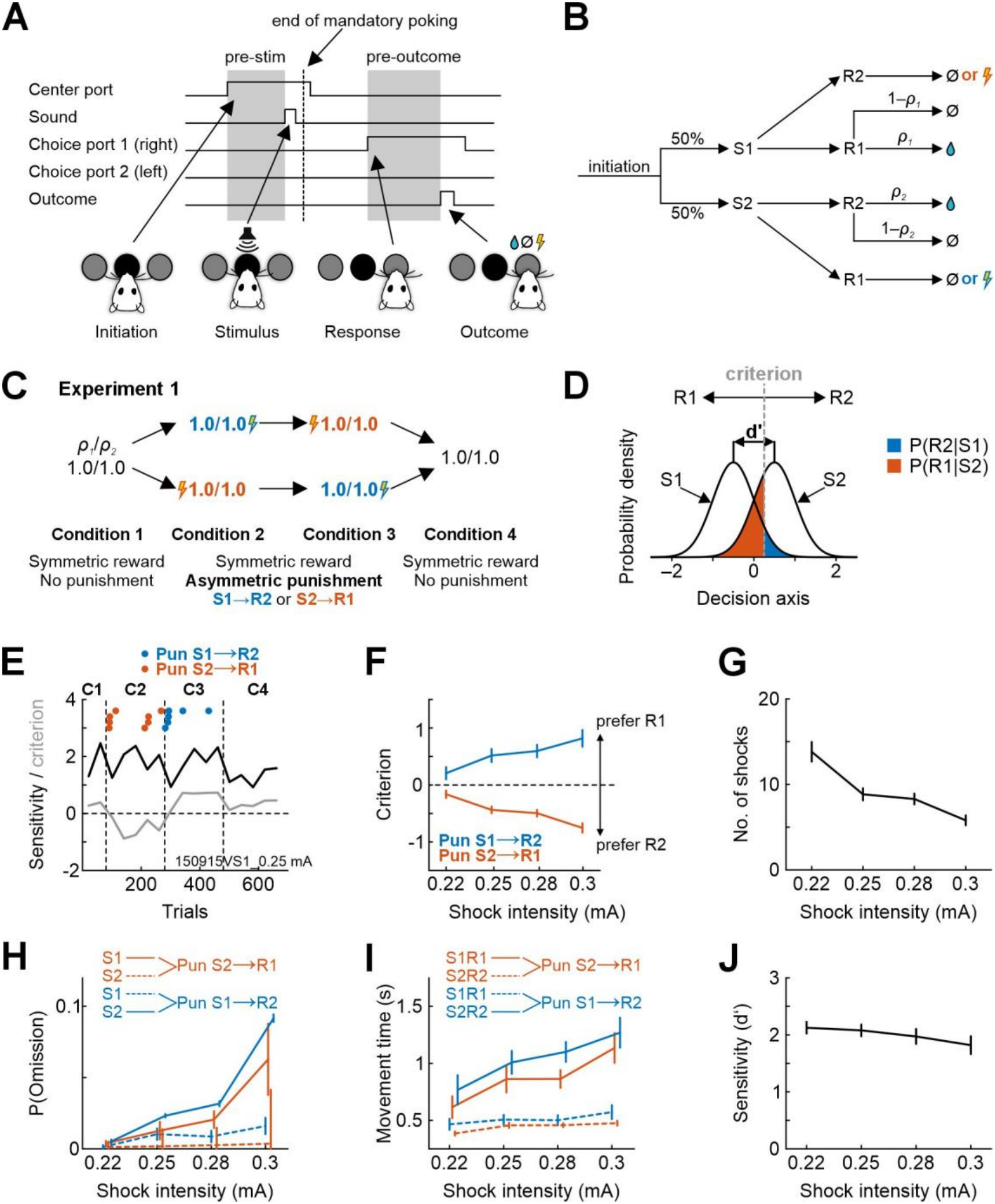
Outline of the behavioral paradigm and effects of foot-shock punishment on behavior (Experiment 1). A) Sequence of events in a single S1→R1 trial (see text for details). B) Flow chart of possible events. *ρ_1_* and *ρ_2_* denote reward probabilities for correct R1 and R2 trials, respectively. Reward probabilities differed according to experimental conditions. C) Session structure in Experiment 1. Each session consisted of four consecutive experimental conditions. Arrows indicate transitions between conditions, number pairs indicate reward probabilities for correct R1/R2 responses. For conditions with punishment, a lightning bolt marks the response that was punished when incorrect. The sequence of punishment conditions – S1→R2 (blue ink) and S2→R1 (red ink) – alternated across days. D) Illustration of signal detection theory (SDT) for two stimuli. The integral of the S1 distribution from negative infinity to the criterion is the fraction of correct S1 trials; the integral of the S2 distribution from the criterion to positive infinity is the fraction of correct S2 trials. Here, the means of S1 and S2 are µ(S1)=-1 and µ(S2)=+1, respectively, and c=+0.5, so P(R1|S1)=0.93 and P(R2|S2)=0.69; the corresponding fractions of incorrect trials (colored areas) are therefore P(R2|S1)=0.07 and P(R1|S2)=0.31. E) Data from an example session. Sensitivity (d’, black) and criterion (c, gray) were calculated over consecutive and non-overlapping blocks of 40 trials; blue dots denote shocks on S1→R2 trials, red dots denote shocks on S2→R1 trials. C1 through C4, conditions as specified in panel C. F) Response bias (criterion) calculated from the last 80 trials of each punished condition as a function of shock intensity. G) Number of shocks (averaged across both punished conditions) as a function of shock intensity. H) Relative frequency of response omissions in the punished conditions as a function of shock intensity, plotted separately for trial types and conditions. I) Movement times as a function of shock intensity, plotted separately for trial types and conditions (correct responses only, entire condition). J) d’ as a function of shock intensity, calculated from the last 80 trials of each punished condition. Panels F–J show mean ± SEM over 44 sessions from three rats.

Experiment 1 (Figure 1C) was conducted to assess the effect of different shock intensities on performance. Each session comprised four conditions with differing contingencies. Correct responses were rewarded throughout, i.e., ρ_1_= P(Reward|S1,R1)=1.0 and ρ_2_=P(Reward|S2,R2)=1.0. In Condition 1 (baseline), animals performed 80 or 120 trials without punishment. In Condition 2 (200 trials), incorrect responses at one choice port were punished with foot shock. In Condition 3 (200 trials), incorrect responses at the other port were punished with foot shock. Finally, Condition 4 was identical to Condition 1 but contained a variable number of trials, allowing animals to perform the task until one hour had elapsed. Four shock intensities were tested (0.22, 0.25, 0.28, and 0.3 mA).

In Experiment 2, we recorded neural activity from six animals implanted with electrode microdrives in the MFC. Electrophysiological sessions consisted of five consecutive conditions with at least 720 trials in total (implying completion of conditions 1–4) and took 60 to 90 minutes to complete (Figure 2A). In the first condition, rats performed 120 or 160 trials with symmetric reward probabilities for correct responses (ρ_1_=ρ_2_=1.0). In the second condition (200 trials), reward probabilities were asymmetric such that 100% of correct responses at one choice port were rewarded, but only 10% of correct responses at the other choice port. The third condition was identical to the second, except that incorrect responses at the choice port associated with higher reward probability were punished with foot shock. In the fourth condition, punishment for incorrect responses was maintained, but reward probability was set to 1 for both types of correct responses. After this last condition, rats were allowed to perform up to 120 additional trials with symmetric reward.

**Figure 2.**
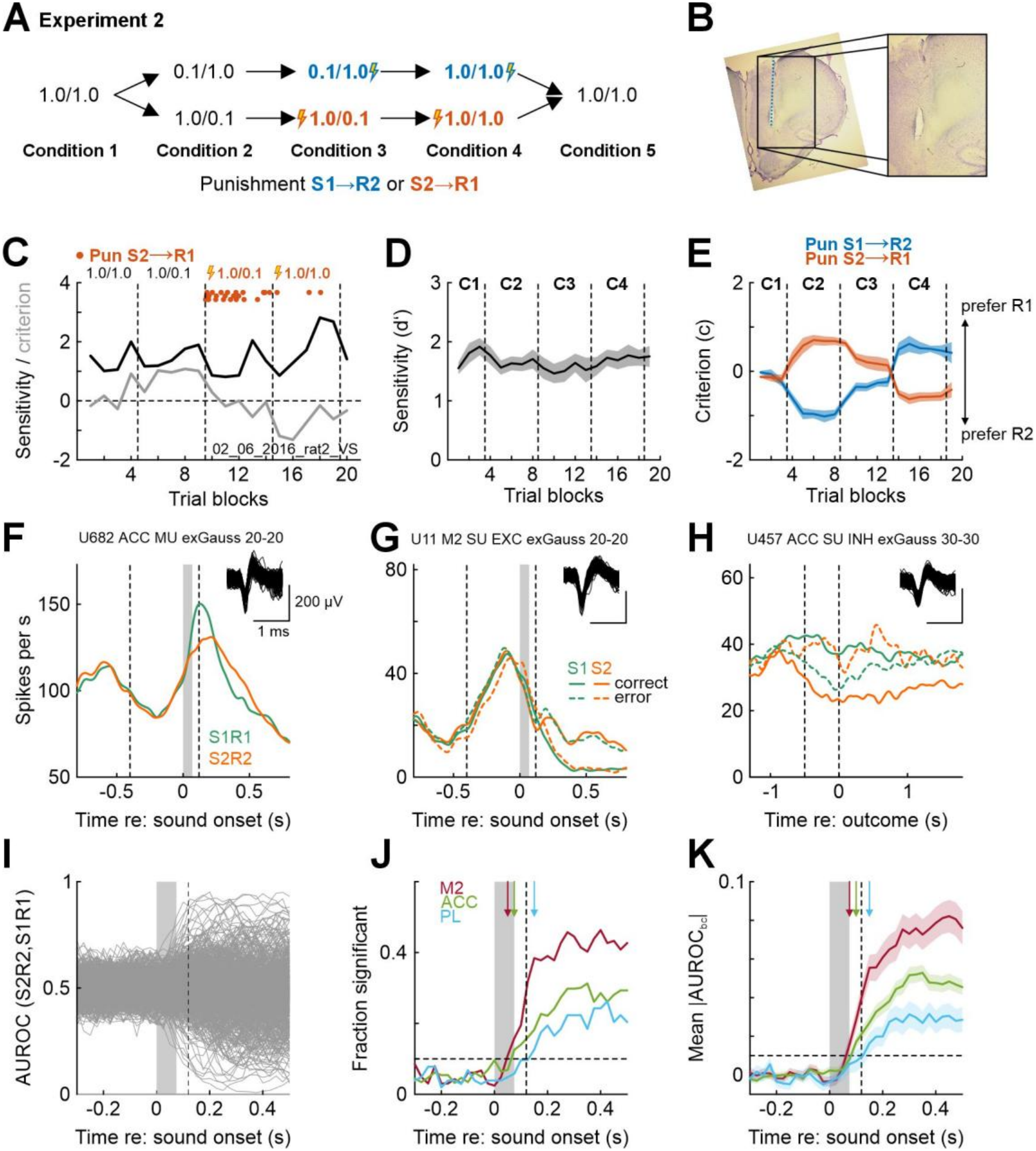
Behavior and neural activity in electrophysiology sessions (Experiment 2). A) Diagram showing the structure of the paradigm. Conventions as in Figure 1C. B) Example Nissl-stained slice with reconstructed electrode track (dotted blue line) located in the MFC. C) Sensitivity (d’, black line) and criterion (gray line) during an example session. Vertical dotted lines separate conditions. Red circles indicate delivered foot shocks. Numbers indicate mean reward probabilities for correct R1/R2 trials; red ink denotes punishment following incorrect R1 responses (i.e., S2→R1 trials). Only data from the first four conditions were analyzed; data from Condition 5 are therefore not plotted. D) Sensitivity (d’) as a function of trial number, averaged over all animals and recording sessions (n=143 from 6 animals) and plotted in non-overlapping windows of 40 trials. Shaded error bars indicate SEM. C1, C2, … etc. denote Condition 1, Condition 2, … E) As in D, but for the decision criterion c, plotted separately for sessions in which S1→R2 (blue) or S2→R1 (red) errors were punished with foot shock in Conditions 3 and 4. F) Spike-density function (SDF) of an example ACC unit for correct S1 (green) and S2 (orange) trials. The SDF was obtained by convolving the peri-stimulus time histogram (1-ms bins) with an exponentially modified Gaussian kernel (τ=10 ms, σ=10 ms). Gray shading marks stimulus presentation; the vertical dotted line at –0.4 s marks the onset of the initialization phase, and the line at +0.12 s marks the offset of the mandatory waiting phase at the center port. This unit shows differential activity early during stimulus presentation. G) As in F, but showing an example M2 unit whose activity differed between left and right responses irrespective of stimulus identity. H) As in F, but showing an example ACC unit aligned to outcome delivery. Only Condition 1 trials were included, in which correct responses were rewarded and incorrect responses had no consequence. I) Discriminability (AUROC) between S1→R1 and S2→R2 trials in Condition 1 for 673 units from three MFC subareas, computed in overlapping 100-ms windows shifted by 25 ms. Gray shading marks the 70-ms stimulus presentation; the dashed vertical lines marks the earliest time of withdrawal from the center port (120 ms). J) Fraction of units in each subarea for which spike count distributions in S1→R1 and S2→R2 trials are significantly different (p<0.05, Wilcoxon rank-sum test), based on the same data as in panel I. Colored arrows mark the time points at which the fractions first consistently exceed 0.1 (dashed horizontal line): M2, 50 ms; ACC, 75 ms; PL, 150 ms. K) Similar to panel J, but showing average baseline-corrected AUROC values, separately for each area (shading represents SEM). Estimated latencies with this method are 75 ms for M2, 100 ms for ACC, and 150 ms for PL.

Experiments 3A and 3B were conducted with four animals with chronically implanted infusion cannulas. Both featured several consecutive conditions with symmetric and asymmetric reward contingencies; Experiment 3B additionally involved a condition with foot shock punishment. In Experiment 3A, animals first performed 120 or 160 trials in Condition 1 with symmetric reward contingencies (ρ_1_=ρ_2_=1.0), then another 120 or 160 trials in which reward probabilities were asymmetric (ρ_1_=0.9 and ρ_2_=0.1 for S1 and S2, respectively, or vice versa; Condition 2), and then another 120 or 160 trials in which the reward probability was reversed (Condition 3). After completing the third condition, animals were allowed to perform additional trials with symmetric reward until satiated (Condition 4, data not analyzed). Experiment 3B was identical to Experiment 3A in block sequence and reinforcement contingencies, except that foot shocks were administered in Condition 3 when animals made an incorrect response at the choice port associated with the higher reward probability for correct responses.

### Surgery

Rats were surgically implanted with either infusion cannulas (n=4) or multi-electrode arrays (n=6). All animals were anesthetized via intraperitoneal injection of medetomidine (0.15 mg/kg), midazolam (2.0 mg/kg) and fentanyl (0.005 mg/kg). Depth of anesthesia was monitored using the toe withdrawal and corneal reflexes, and additional doses of anesthetic were administered as needed. Body temperature was continuously maintained at 37 °C. After shaving of the head, the animal was placed in a stereotaxic frame and the head was secured with atraumatic ear bars. Six holes were drilled into the skull for the insertion of miniature stainless steel screws. Craniotomies were performed over the left MFC for electrophysiology, or over both hemispheres for pharmacological experiments. Implantation coordinates were based on previous studies of MFC (Moorman and Aston-Jones, 2015; Dalton et al., 2016).

For pharmacological experiments, stainless steel guide cannulas (C315G, 0.5 mm diameter; PlasticsOne, USA) were targeted to the medial frontal cortex at the following coordinates: AP +3 mm, ML ±0.6 mm relative to bregma, and DV –3.1 mm below the dura. Cannulas were inserted slowly at an angle of 10° towards the midline and fixed with dental cement. Dummy cannulas were inserted into the guide cannulas to prevent entry of debris.

For electrophysiological experiments, custom-made multi-electrode microdrives (Bilkey and Muir, 1999) consisting of 16 nichrome microwires (single wires or stereotrodes, diameter 17 µm; A-M Systems, USA) gold-plated to an impedance ∼100 kOhm were implanted in the left medial frontal cortex of six rats. Coordinates for stereotaxic surgery were AP +2.9 mm and ML ±0.6 mm. Electrode bundles were moved downward by approximately 125 µm after each recording session to sample new units in the next session. This allowed us to record units from several MFC subareas, namely secondary motor cortex (M2), anterior cingulate cortex (ACC), and prelimbic cortex (PL); the latter two are commonly referred to as the rodent medial prefrontal cortex (Laubach et al., 2018).

After cannulas or electrodes were in place, antibiotic ointment was applied to the craniotomy site, which was then sealed with dental cement. The wound was sutured, the animal was removed from the stereotaxic apparatus and returned to its home cage. Anesthesia was reversed by subcutaneous injection of atipamezole (0.75 mg/kg), flumazenil (0.2 mg/kg) and naloxone (0.12 mg/kg). Animals were treated with an analgetic (carprofen, 4 mg/kg, s.c.) and an antibiotic (enrofloxacin, 10 mg/kg, p.o.) for at least two days after surgery. Rats were allowed to recover for at least 10 days before resuming behavioral training.

### Pharmacology

The GABA-A receptor agonist muscimol (Sigma-Aldrich, USA) was dissolved in physiological saline at a concentration of 1 µg/µL and stored in a freezer at −18 °C. For daily infusions, rats were mildly anesthetized with isoflurane (2% in pure oxygen). An injection cannula (C315I, PlasticsOne) was connected via thin plastic tubing to a microinfusion syringe (Hamilton, USA). Either saline or muscimol was infused into the brain at a flow rate of 0.25 µL/min by an automated infusion pump (Pump 11 Elite, Harvard Apparatus, USA). After the infusion was complete, the injector cannulas were left in place for another minute to allow for diffusion of the solution. Isoflurane was then discontinued and rats were returned to their home cage for 45 min before the start of the behavioral session.

Initially, rats were tested with 0.5 μg muscimol per hemisphere. However, this dose resulted in moderate to strong behavioral suppression in some animals and sessions. We therefore gradually reduced the dose until animals performed the minimum number of trials per session, resulting in doses of 0.15 μg per hemisphere for two animals and 0.3 and 0.4 μg per hemisphere for the two others. Previous studies have shown that comparable amounts of muscimol silence cortical activity for several hours within a radius of ∼2 mm (Krupa et al., 1999). We included all sessions for analysis in which animals successfully completed the first three experimental conditions.

Before the start of Experiments 2 and 3B, foot shock intensity was titrated individually for each animal such that it was mildly aversive, as indicated by a measurable but incomplete reduction of the punished response. Pharmacological manipulations during shock administration commenced after titration was complete. Shock intensities were identical across saline and muscimol sessions for each animal.

### Electrophysiology

Extracellular signals were acquired using a 16-channel unity-gain headstage connected to the chronically implanted multi-electrode array. Neuronal responses were amplified 1000-fold, bandpass-filtered (500–5000 Hz; npi electronic, Germany), and digitized at 20 kHz by a Power-1401-3 AD converter running Spike2 software. During offline processing, continuous raw data from all channels was digitally band-pass filtered from 500 Hz to 5000 Hz, and putative action potentials were detected using amplitude thresholds. Spike sorting was conducted manually using a combination of principal component analysis and feature-based waveform analysis. Spikes with similar features were grouped into clusters. Evaluation of spike-sorting quality was performed with custom software written in Matlab (The Mathworks, USA) and is available through Matlab Central File Exchange (#37339; also see (Stüttgen, 2026)). All units were required to have stable waveform amplitudes and firing rates, indicated by the coefficient of variation of the peak-to-peak waveform amplitudes (CV_amp_<0.25) and the firing rates averaged over 1-min bins (CV_FR_<0.3). Units were classified as single- or multi-units according to the following criteria: for electrode channels from which only one unit was isolated in a given session, the unit was designated a ‘single unit’ when 1) its signal-to-noise ratio (SNR) was larger than 8, and 2) fewer than 1.5% of inter-spike intervals violated the absolute refractory period (2 ms). SNR was calculated as the difference of the maximum and minimum voltages of the averaged waveform, divided by the 1%-Winsorized standard deviation of the noise distribution. For channels from which multiple units were isolated, a unit was classified as a single unit only when it met both of the above criteria and additionally had an L_ratio_<0.3 (L_ratio_ is a measure of cluster isolation and was calculated on the basis of the first three principal components of the spike waveforms; (Schmitzer-Torbert et al., 2005). This resulted in a data set of 673 units, out of which 497 were classified as single units and the remaining 176 as multi-units. This set of units was used for the analyses restricted to Condition 1; the results of these analyses are shown in Figures 2, 3, and Supplemental Figure 2. For the criterion coding analysis (Figure 4), 70 units were excluded whose average waveforms differed by more than one standard deviation between any two 5-minute segments of a session. This was done to reduce the effect of slow firing-rate fluctuations (resulting from electrode drift) on the correlation analysis (see below).

### Histology

After completion of the experiments, rats were deeply anesthetized with an intraperitoneal injection of ketamine/xylazine and transcardially perfused with 0.9% saline solution followed by 4% paraformaldehyde (PFA). Animals were then decapitated, and the brains were removed, post-fixed in PFA and then transferred to a 30% sucrose solution. After several days, brains were embedded in a cryoembedding compound (Tissue-Tek) and sectioned on a cryostat. Coronal sections (100 μm) were mounted on glass slides and Nissl-stained. Electrode tracks and cannula positioning were visualized using light microscopy. Cannula and electrode placement was estimated according to the atlas of (Paxinos and Watson, 2013).

### Analysis of the behavioral data

Signal detection theory indices d’ and c were computed from hit and false alarm rates (HR, P(R2|S2), and FAR, P(R2|S1), respectively) according to the following formulas: d’ = Φ^−1^(HR) – Φ^−1^(FAR) and c = –0.5 × (Φ^−1^(HR) + Φ^−1^(FAR)), where Φ^−1^ denotes the inverse of the cumulative normal distribution function (Hautus et al., 2022). The measure d’, or sensitivity, reflects stimulus discriminability, whereas c, or criterion, quantifies the response bias, i.e., the tendency to emit one response more frequently than the other, regardless of stimulus. A d’ of 2 corresponds to 84% discrimination performance when c=0.

For statistical analysis of the behavioral data, we fitted linear mixed-effects models (LME; (Baayen et al., 2008; Aarts et al., 2014). The general mixed model formula is: Y ∼ 1 + X_1_ + X_2_ + X_1_ × X_2_ + (1|subject), where Y is the dependent variable (e.g., criterion) and X_1_ and X_2_ are independent (predictor) variables (e.g., shock intensity and punished response in Experiment 1). Terms on the right side of the | operator are treated as random factors and serve to account for inter-subject variability. Analysis through LME models was chosen because each animal was tested multiple times, resulting in non-independent observations.

### Signal detection theory-based model

Behavioral data were analyzed with a signal detection theory- (SDT) based cognitive model of adaptive criterion setting (Stüttgen et al., 2013, 2024). The principles of SDT are sketched in Figure 1D. Briefly, SDT assumes that a sensory stimulus gives rise to a noisy internal representation – the sensory evidence. Presentation of S1 or S2 is treated akin to drawing a random sample x from either of two normal distributions with means µ(S1) and µ(S2), respectively. The distance between the two distributions is the sensitivity d’; the more they overlap, the smaller d’ and the more incorrect responses occur. On each trial, a random value x is drawn from either the S1 or the S2 distribution. The observer bases their decision on whether x falls above or below a criterion value c. Specifically, if x<c, the observer will respond “S1” (emit R1); if x>c, they will respond “S2” (emit R2). The decision criterion is a latent variable that determines the tendency to emit one response over another (“response bias”) independently of perceptual sensitivity. A criterion of 0 means that the observer is unbiased: R1 and R2 are emitted equally often when S1 and S2 are equally likely. Criterion values >0 (as in Figure 1D) indicate a bias towards R1, values <0 a bias towards R2. For a more extensive treatment, see (Hautus et al., 2022).

Importantly, SDT does not specify a mechanism by which an observer adopts a certain criterion value (Green and Swets, 1988). Our model, based on seminal work by (Kac, 1969) and (Dorfman and Biderman, 1971; Dorfman et al., 1975), addresses this gap by assuming that the observer updates their criterion based on the outcome of each choice.

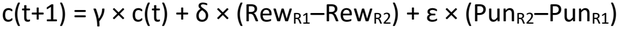

Here, c(t+1) denotes the criterion in the next trial, c(t) the criterion on the current trial, γ the leak rate (range 0–1, typically >0.8, implementing leaky integration of past outcomes), and δ the reward learning rate. Rew_R1_ and Rew_R2_ denote reward for R1 and R2, respectively, and are set to 1 if reward was obtained and 0 otherwise. Thus, following reward for R1, the criterion is incremented by δ, whereas following reward for R2, the criterion is decremented by δ. Whenever punishment is received on a given trial, the corresponding punishment variable, Pun_R1_ or Pun_R2_, is set to 1, and the criterion is shifted according to the punishment learning rate ε. The fitting procedure is described in detail in (Stüttgen et al., 2013, 2024).

For forward simulations, we first created a “standard” model with typical parameter values (close to medians of the fits obtained in Experiments 3A and 3B). The parameters of this standard model were d’=2, γ=0.93, δ=0.1, and ε=0.2. This model was simulated 50 times under the contingencies used in Experiments 3A (reward probabilities for S1→R1/S2→R2 of 1.0/1.0, 0.9/0.1, 0.1/0.9, 1.0/1.0, 200 trials per condition) and Experiment 3B (identical to Experiment 3A, but with punishment for S1→R2 in Condition 3). Next, the standard model was modified in an attempt to reproduce the effects of MFC inactivation. The “impaired” models featured either 1) a reduced d’ value of 1.5, 2) impaired response selection by adding criterion noise, 3) an increased reward learning rate (δ=0.15), or 4) no learning after punishments (ε=0). In the model with impaired response selection, the criterion is perturbed by adding Gaussian noise with a mean of 0 and a standard deviation of 0.2 in each trial. This perturbed criterion value is used for the perceptual decision as well as for criterion updating. One alternative way to model impaired response selection is to emit a random response in a random subset of trials; this produced similar results. We tested various combinations of the listed impairments. Finally, the model was fitted to each simulated data set to assess parameter recovery.

### Analysis of the electrophysiological data

Neuronal discrimination performance based on spike counts was quantified through receiver operating characteristic (ROC) analysis (Green and Swets, 1988). The area under the ROC curve (AUROC) gives the probability of correct responses in a two-alternative forced choice (2AFC) task. An AUROC value of 0.5 implies that two spike count distributions overlap, whereas values of 1 and 0 occur only when all values from one distribution are larger or smaller than those from the other. Spike counts and AUROC values were compared using the Wilcoxon rank-sum test.

Multiple regression analysis of spike counts was conducted to examine the relationship between neuronal spike counts on a given trial, S(t), and several predictor variables:

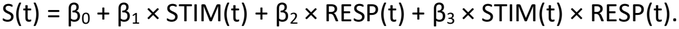

All predictors were effects-coded (+1 and -1). The variable stimulus (STIM) represents the stimulus (S1 or S2), RESP indicates the response (R1 or R2), and their interaction indicates (in Condition 1, where all correct responses were rewarded) whether a reward was obtained (+1) or not (−1). In the Results section, we therefore refer to the interaction of STIM and RESP as “Reward”. The coefficients β_0_ to β_3_ are the corresponding regression coefficients. To test for history effects, we analyzed spike counts in the previous trial t–1 in a separate regression model:

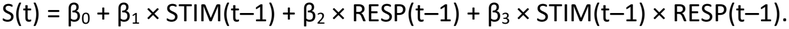

Since STIM and RESP were positively correlated (because animals responded correctly on >50% of trials), we investigated variance inflation factors and found them to be small (median VIF=1.44), so there was no need to control for multicollinearity. To check for suppression effects, we inspected the products of each predictor’s (zero-order) correlation with spike counts and their respective beta coefficients and found no evidence of suppression (all products >-0.03). We conclude that β coefficients and semipartial correlation coefficients reliably estimate the effect of the three predictors on neural firing rates.

Cluster analyses on firing rate vectors were conducted as follows. First, for every neuron, we calculated mean firing rates during the outcome epoch for each of four possible outcomes: S1 followed by R1 (S1→R1), S2→R1, S1→R2, and S2→R2 (counting spikes from +0.7 s until +1.0 s after choice port entry; in rewarded trials, this equates to +0.2 s until +0.5 s after water delivery). We then performed separate cluster analyses for three subsets of units: those with significant beta coefficients for each of the three predictors from the multiple regression analysis. The results shown in Figure 3F are from hierarchical agglomerative clustering, using the average firing rates of units as the linkage measure and correlation as the distance metric. Using k-means instead gave qualitatively similar results, as well as specifying three, five, or six clusters instead of four.

**Figure 3.**
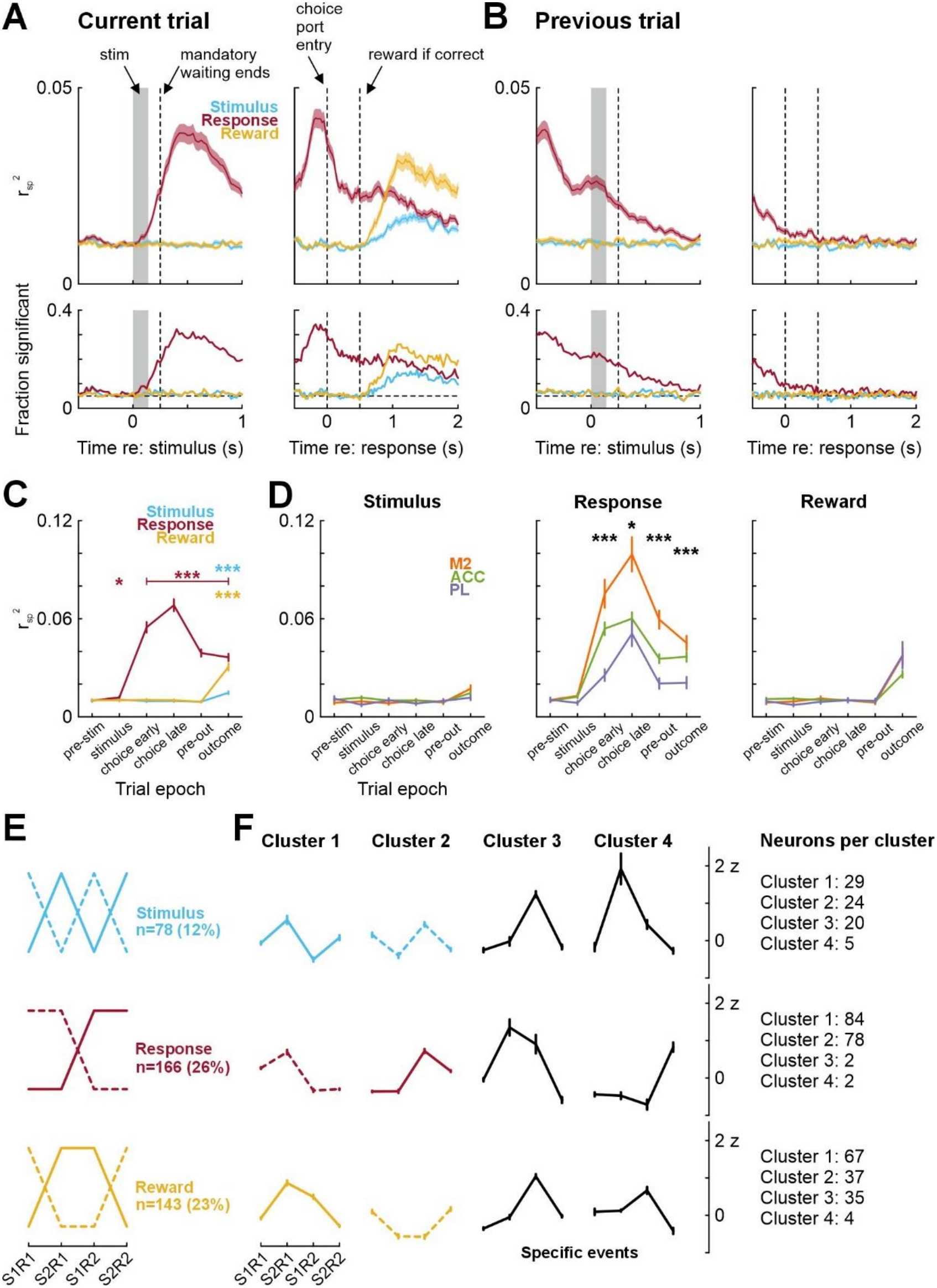
Multiple regression analysis of MFC coding properties. A) Top left panel: average squared semipartial correlation coefficients (means and standard errors) for factors stimulus, response, and their interaction (i.e., reward). Regressions were computed on spike counts in windows of 100 ms, shifted by 25 ms, relative to stimulus onset. Gray shading highlights stimulus presentation, the dashed vertical line denotes the end of the mandatory waiting epoch after stimulus offset. The bottom panel shows the corresponding fraction of significant regression coefficients. Right panels: same as left, but aligned to the response (side poke in; the outcome followed 500 ms later). B) Same as A, but regressors were taken from the immediately preceding trials. C) Average semipartial correlation coefficients in different trial epochs. Analysis windows were 300 ms long, except for the stimulus window (150 ms), and covered -300 to 0 ms (pre-stim), 0 to 300 ms relative to center port poke out (choice early), -300 to 0 ms relative to side poke in (choice late), 200 ms to 500 ms after side poke in (pre-outcome), and 700 to 1000 ms after side poke in (reward or reward omission). Asterisks indicate statistically significant differences for each regressor relative to its baseline (i.e., pre-stimulus) value (Wilcoxon signed-rank test, * p<0.05, ** p<0.01, *** p<0.001). D) As in C, but split up according to MFC subareas. Black asterisks in the middle panel indicate significant differences between MFC subareas for a given trial epoch (Friedman test). E) Simplified illustration of firing rate patterns expected for pure coding of each of the three predictors. From left to right, firing rates expected for S1→R1, S2→R1, S1→R2, S2→R2. Solid lines: S2, R2, reward; broken lines: S1, R1, reward omission. F) Average firing rates for each of four clusters (z-scored, mean ± SEM) for each of the three predictors. Color and line codes as in panel E. Clusters whose firing patterns cannot be unambiguously assigned to the stereotypical patterns in panel E are plotted in black, indicating event-specific coding. Note that some units can have significant regression coefficients for more than one predictor.

Since electrical artifacts precluded measuring neural activity during foot-shock punishment, we instead focused on activity during the pre-stimulus epoch in the trial immediately following punishment and contrasted this with activity following reward at the same port. To that end, we obtained spike count distributions for each unit in 1) all trials following punishment and 2) trials following reward obtained at the same port which occurred after the first and before the last punishment in that session. To obtain a reference distribution, we applied the same procedure for trials during Condition 2, i.e., before any punishment was applied, this time focusing on trials following both rewarded and non-rewarded (but unpunished) responses at the same port which provided punishment in the subsequent condition. We subsampled trials from each of the above four situations with the minimum trial number for any situation (but always at least ten) and conducted Wilcoxon rank-sum tests separately for spike counts from each of the two conditions.

To examine whether MFC neurons represent the animals’ response bias indexed by the decision criterion, we calculated criterion and firing rates in consecutive non-overlapping blocks of 40 trials. For firing rate estimation, we focused on the last 300 ms before stimulus onset. The two time series then were correlated, and the statistical significance of each correlation was assessed using two complementary approaches: first, statistical significance was determined by comparing the p-value of each correlation under the standard assumption of Fisher-distributed coefficients. However, as demonstrated by (Elber-Dorozko and Loewenstein, 2018), correlations between two autocorrelated time series may be inflated, leading to increased false-positive rates. Therefore, to avoid this confound, we secondly adopted a permutation test suggested by the authors and shown to yield acceptable false-positive rates. For the permutation test, the firing rate vector of a given session was correlated with each of the criterion vectors from all other behavioral sessions to obtain t-values. This way, we obtained a null distribution of t-values, and the null hypothesis of r=0 was rejected when the actual t-value of the correlation between firing rate vector and the criterion vector from the same session fell into the upper or lower 2.5% of this distribution. Note that this approach is highly conservative (i.e., low-powered) for two reasons: First, in simulations conducted by Elber-Dorozko and Loewenstein, this test rendered only about 30% of true non-zero correlations significant (i.e., the statistical power was only 0.3, resulting in a 70% false-negative rate). Second, the distribution of t-values from session permutations was very wide because criterion measurements were strongly correlated across separate behavioral sessions (median |r|=0.68) due to the structure of our paradigm, in which only two possible sequences of experimental conditions were realized. Intuitively, the number of significant units obtained from the first approach may be regarded as an upper bound, while the number of significant units obtained from the second approach may be viewed as a lower bound.

All analyses were performed in Matlab R2022b or 2023b. Null-hypothesis statistical testing was conducted with an α level of 0.05.

## Results

### Punishment affects several aspects of behavior in an intensity-dependent manner

We first asked whether rats adapt perceptual decisions to punishment by shifting response bias while maintaining perceptual discrimination. Rats performed a single-interval forced-choice (SIFC) auditory discrimination task (Figure 1AB) in which punishment for incorrect responses alternated between the two choice ports while sensory stimuli remained unchanged. Rats initiated each trial by poking into the center port of a three-port chamber (Figure 1A). After a 400-ms delay, one of two sounds (S1 or S2) was presented, and rats had to keep their nose in the port until 50 ms after stimulus offset before withdrawing from the center port and responding at one of the two lateral choice ports. Stimuli were selected such that well-trained animals achieved around 80% classification performance. Correct responses (i.e., S1→R1 or S2→R2) triggered water delivery at the corresponding nose port. Incorrect responses (i.e., S1→R2 or S2→R1) were either inconsequential or followed by 1-s foot-shock punishment, depending on the current experimental condition (Figure 1BC).

In Experiment 1, animals first completed 80 or 120 baseline trials (Condition 1) without punishment. During Condition 2, incorrect responses at one of the two choice ports were punished with a 1-s foot shock for 200 trials. In Condition 3, punishment was delivered for incorrect responses at the opposite port for another 200 trials. Finally, punishment was discontinued and animals were allowed to perform the task until 60 minutes had elapsed (Condition 4; Figure 1C).

We describe behavior with two indices from signal detection theory (SDT). SDT is a well-established framework for describing perceptual decision-making under uncertainty (Hautus et al., 2022); its principles are illustrated in Figure 1D and sketched in Methods. The index d’ (sensitivity) quantifies how well S1 and S2 can be discriminated; the criterion c quantifies response bias, i.e., the tendency to emit one response more often than the other. A criterion of 0 means no bias. Positive values (as in Figure 1D) indicate a bias towards R1, which could arise, for example, if correct R1 responses were rewarded more often than correct R2 responses; negative values indicate a bias towards R2.

Each animal was tested across a range of shock intensities (0.22, 0.25, 0.28, and 0.3 mA). Punishment shifted the criterion away from the port associated with risk of punishment (see example session in Figure 1E). The magnitude of the bias (the deviation of c from 0) increased monotonically with shock intensity, and its direction depended on which response was punished (Figure 1F; interaction between punishment-associated stimulus and shock intensity, linear mixed-effects model (LME) t(84)=5.6, p<10^−6^). The criterion was thus adjusted in a graded manner with shock intensity rather than shifting all-or-none. Only a few punishments were required to induce a significant response bias: animals received less than 15 shocks per 200-trial condition on average, and this number further decreased with increasing shock intensity (Figure 1G, LME, t(84)=4.2, p<10^−4^). This decrease reflects an adaptive shift in response bias that reduces the number of both correct and incorrect responses at the punished port.

One pervasive issue in experiments on punishment is a general suppression of behavior (ascribed to a Pavlovian stimulus-outcome association of the task setting and the punisher; (Jean-Richard-Dit-Bressel et al., 2018)). Low to moderate shock intensities ensured that animals performed hundreds of trials despite the risk of punishment. Although the number of response omissions (i.e., trials that were initiated but in which no response was recorded) increased significantly with shock intensity (LME, t(86)=4.6, p<10^−4^), their overall frequency remained low, averaging less than 10 omissions per 200 trials even at the highest shock intensity. Omissions were not indiscriminate but were more frequent when the stimulus instructed the punished response (LME, interaction between shock intensity and punished response t(172)=3.4, p<10^−3^; Figure 1H). Punishment thus produced only mild suppression, restricted to the response associated with risk of punishment.

Movement times were a further sensitive measure of the effect of punishment: when a specific choice port was associated with punishment, animals took significantly longer to move toward that port, and this effect increased with shock intensity (LME, interaction between shock intensity and punished response, t(172)=4.0, p<10^−4^; Figure 1I). Despite marked effects of punishment on response bias, response omissions and movement times, perceptual sensitivity (d’) remained stable across all tested shock intensities (Figure 1J, LME, t(84)=1.7, p=0.09). Punishment thus altered how sensory evidence is translated into a choice rather than impairing discrimination.

In sum, punishment biased perceptual choices in an intensity-dependent manner while leaving perceptual sensitivity largely intact. The effects were selective: animals shifted their bias away from the punished option, omitted more responses when the instructed choice carried a risk of punishment, and moved more slowly towards the punished port. Animals thus incorporated the expected consequences of their choices into their decision strategy, which allowed us to ask how MFC supports this adjustment.

### Neuronal firing rates encode choice and outcome but not stimulus identity

We next recorded neural activity in MFC during task performance (Experiment 2). We reasoned that neuronal activity might reflect aspects of the decision process, such as the stimuli and the selected response, and might track the dynamically changing decision criterion.

Rats implanted with microdrive electrode arrays in MFC performed a modified version of the Experiment 1 procedure (Figure 2A). After 120 or 160 baseline trials in which all correct responses were rewarded (Condition 1), the reward probability for one of the two responses (changing randomly from day to day) was set to 0.1 for 200 trials (Condition 2). Next, incorrect responses at the more profitable port (P(Reward|correct) = 1.0) were punished (Condition 3). This schedule also lasted 200 trials. In Condition 4, P(Reward|correct) was again set to 1.0 for both stimuli, with the punishment contingency maintained. Finally, in Condition 5, all correct responses were rewarded, and no foot-shock punishment was administered (same as in Condition 1). We therefore expected a bias towards the more profitable port in Condition 2, a reduced bias towards that port in Condition 3 as animals trade off positive and negative consequences, and a bias towards towards the unpunished port in Condition 4. Animals had to initiate at least 720 trials to successfully complete the first four mandatory experimental conditions (data from Condition 5 was not analyzed). We recorded neuronal activity along the medial bank of frontal cortex during task performance (Figure 2B).

In the example session shown in Figure 2C, perceptual sensitivity (d’, black line) fluctuated across blocks without a systematic trend over the session. In contrast, the decision criterion c (gray) changed systematically from one condition to the next. In Condition 2, the rat expectedly developed a bias towards the more profitable port. Introduction of punishment in Condition 3 decreased that bias, indicating that the rat traded off reward and punishment probabilities while maintaining perceptual sensitivity. Finally, in Condition 4 the bias shifted towards the unpunished response.

We obtained data from 143 sessions from six rats which contributed between 7 and 40 sessions each (24 sessions on average). Across all sessions, the mean percentage of correct choices was 75% (corresponding to d’=1.45). Averaged across rats, d’ exhibited slight fluctuations across the session, with a small but significant decrease around the middle of the session, coinciding with the introduction of punishment (LME, t(568)=3.5, p<10^−3^; Figure 2D). Perceptual sensitivity was thus not completely invariant, but its modest fluctuations compared with the pronounced criterion shifts indicate that adaptation was expressed primarily through response bias.

As in the example session, rats adjusted their choices to the current reward and punishment contingencies (Figure 2E). During Condition 1 (baseline, symmetric reward), the criterion was close to 0, indicating that the animals did not show a systematic bias towards either side. In Condition 2 (asymmetric reward), animals were biased towards the option associated with the higher reward probability. This shift was already apparent within the first 40 trials after the contingency change, indicating rapid adaptation to the new reward probabilities. In Condition 3, foot-shock punishment was introduced for incorrect responses at the more profitable port, reducing the previously established bias towards that response. In Condition 4, reward probability was again symmetric, but punishment remained associated with the same response, shifting the criterion further towards the unpunished alternative. The transitions across Conditions 2–4 show that the criterion tracked the balance of positive and negative consequences of the two alternatives.

Criterion values at the end of Conditions 2–4 were significantly different from the criterion during baseline (LME, all p<0.05, df=566), and the criterion also changed significantly between adjacent conditions (LME, both p<10^−24^, df=282). Movement times and response omissions changed with the contingencies as in Experiment 1 (Supplemental Figure 1). The multiple within-session contingency changes induced substantial criterion variation and thus provided a strong basis for testing whether MFC activity tracked the criterion.

Figure 2FGH shows spike-density functions from three example units. Many MFC neurons exhibited systematic temporal changes – ramping up, ramping down, or a combination thereof – during the 400-ms pre-stimulus baseline epoch (48%, 33%, and 38% in M2, ACC, and PL, respectively; p < 0.05, Friedman test over spike count distributions in four consecutive 100-ms windows in Condition 1), as previously shown and proposed to constitute a signal estimating time (e.g., (Ding et al., 2026)). Qualitatively, few neurons differentiated between S1 and S2 during the stimulus epoch (example in Figure 2F), whereas many were modulated by the response in the response epoch, independent of the stimulus (see example in Figure 2G). Finally, many neurons were sensitive to trial outcome (in Condition 1, reward or reward omission after errors): Figure 2H shows a neuron that already fired differentially during the pre-outcome epoch while the animal maintained poking into the choice port (from -0.5 to 0 s).

Overall, we recorded 497 single units and 176 multi-units from the left MFC of six rats in 143 behavioral sessions. Analyses with and without multi-units gave highly similar results, so all units were pooled. To determine whether MFC neurons discriminate between stimulus-response combinations, we computed the area under the receiver operating characteristic (AUROC) curve for spike count distributions in S1→R1 and S2→R2 trials (i.e., correct trials only) using moving windows of 100 ms relative to stimulus onset (Figure 2I). Many neurons exhibited significant discriminability by either increasing or decreasing firing rate shortly after stimulus onset (indicated by AUROC values >0.5 and <0.5, respectively). To estimate the latency at which units in a given subarea began to discriminate the two types of trials, we calculated the fraction of units with significant differences in spike counts and found that chance expectation is exceeded first in M2 (50 ms), then in ACC (75 ms), and last in PL (150 ms; Figure 2J). Latency estimates based on AUROC yielded similar results (Figure 2K). Neurons in M2 and ACC, but not PL, thus carried information about the current stimulus-response combination already during stimulus presentation or before animals could leave the center port. This early discrimination fulfills a temporal prerequisite for involvement in decision formation.

The analysis above included only correct trials, in which stimulus and response are perfectly confounded (S1 always followed by R1, S2 by R2), making it impossible to distinguish stimulus-related from response-related activity on the basis of these trials alone. To isolate potential stimulus coding, we restricted the analysis to the 70-ms stimulus presentation epoch, allowing for a 20-ms response latency to minimize contamination with response execution (Rodgers and DeWeese, 2014). Although many previous studies have reported coding for behaviorally relevant stimuli in MFC (e.g., (Wang et al., 2015b; Le Merre et al., 2018), we found that only 5% (34/673) of all MFC units discriminated significantly between the stimuli in that epoch (Wilcoxon rank-sum test, p<0.05; M2: 4/164, 2.4%, ACC: 24/406, 5.9%, PL: 6/103, 5.8%; Supplemental Figure 2A).

In contrast, a large fraction (313/673, 47%) of MFC neurons showed response-related firing (analyzing spike counts from -300 ms to 0 ms relative to nose entry into the choice ports), as reported previously (Zaksas and Pasternak, 2006; Hussar and Pasternak, 2009; Brockett et al., 2020; Stalter et al., 2020). Among these response-selective units, 62% favored the contralateral response (Supplemental Figure 2B). Response coding tended to be less prevalent in ventral than in dorsal MFC, being highest in M2 (91/164, 55%), and lower in ACC (183/406, 45%) and PL (39/103, 38%), although the difference was not significant (Χ^2^ test, p=0.10). Additionally, spike counts between S1 and S2 on correct trials were highly negatively correlated with the corresponding AUROC values on error trials (r=-0.77, p<10^-130^) in which the same stimulus was followed by the opposite response – S1 was followed by R2 and S2 by R1. This strongly indicates that the observed discrimination primarily reflected response coding rather than stimulus coding.

Response coding persisted well into the pre-outcome epoch after movement had ceased: 35% of all MFC units still exhibited significantly different spike counts between +200 ms to +500 ms after nose entry into the left or right choice port (correct trials only; note that reward delivery occurred 500 ms after port entry; Supplemental Figure 2CD). Response-related activity was thus not confined to movement execution but persisted while animals awaited the outcome.

Few MFC neurons were sensitive to reward expectation: 21 (3.1%) and 48 (7.1%) neurons fired differentially in correct and incorrect R1/R2 trials during the pre-outcome epoch, respectively. In contrast, 179/673 (27%) of units changed their firing rate during reward delivery (comparing spike counts during 300 ms pre-reward to +0.2 until +0.5 s relative to water pump activation), and this was more pronounced in PL than in ACC or M2 (39, 96, and 44 units, corresponding to 38%, 24%, and 27%, respectively; Χ^2^ test, p=0.044).

To explicitly disentangle stimulus from response coding, we performed a multiple linear regression of spike counts with stimulus identity (S1 vs. S2), response (R1 vs. R2), and reward (the stimulus × response interaction, i.e., reward vs. reward omission) as predictors, again analyzing only trials from Condition 1 (to avoid confounding of general coding properties with dynamic changes during adaptive behavior). Relative to stimulus onset, only the response was represented, irrespective of stimulus identity, as shown by the fraction of significant neurons and by the average squared semipartial correlation coefficients (the variance in spike counts uniquely explained by each predictor; Figure 3A, left panels). Only 43/673 (6.4%) of all units had significant semipartial correlations for the factor stimulus (M2: 7.9%, ACC: 6.9%, PL: 1.9%), which is not significantly different from chance expectation (5%; one-sided binomial test; Supplemental Figure 2F). The regression thus confirmed that the apparent discrimination between S1→R1 and S2→R2 trials is largely explained by the chosen response rather than by stimulus identity.

When computed relative to choice port entry, the response representation gradually weakened over time, and once the outcome was revealed, all three factors – stimulus, response, and reward – were represented in MFC neurons (Figure 3A, right panels). Response coding in MFC was significant in all analyzed trial epochs with the exception of the pre-stimulus waiting epoch, while stimulus and reward effects became significant only during the outcome epoch (Figure 3C). This pattern was evident across the three MFC subareas, and effect sizes (i.e., semipartial correlations) decreased from dorsal to ventral such that M2 > ACC > PL (Figure 3D). This suggests a dorsal-to-ventral gradient in the strength of task-related coding within MFC.

It has previously been reported that MFC contains information not only about the current trial events but also about preceding trials. When regressing spike counts in trial t on events in trial t-1, we found that coding of the previous response persisted into the subsequent trial and gradually weakened over time. In contrast, neither the identity of the preceding stimulus nor whether the previous trial was rewarded was encoded in neural activity (Figure 3B). Trial-history signals in MFC were thus dominated by a persistent trace of the previous choice.

In sum, we found no evidence that MFC neurons encode stimulus identity. Firing was instead strongly influenced by the ongoing response in a direction-specific manner, and this response signal lasted for several hundred milliseconds into the pre-outcome epoch and even into the next trial.

### MFC neurons signal stimulus, response, and reward during the outcome epoch

Multiple regression analysis produced significant regression coefficients for stimulus, response, and reward predictors during the outcome epoch (Figure 3AC). Because main effects are difficult to interpret when their interaction (here: reward) is significant, we inspected the firing rate patterns of all units during this epoch. For each unit, we calculated the mean firing rate for the four possible outcomes (S1→R1, S2→R1, S1→R2, S2→R2) and clustered the units with significant coefficients for each predictor (see Methods). Units coding purely for one predictor should show one of two characteristic patterns (Figure 3E). As expected, the two largest clusters for each predictor exhibited relatively pure encoding of the respective predictor, while the other, smaller clusters could be viewed as coding for one specific event – mostly, response omission at either the left or the right port (Figure 3F). During the outcome epoch, a substantial fraction of units selectively coded a) either of the two responses, or b) reward omission (about 70-80 or 12% of units each). Additional smaller subsets of units (about 20-40 or 3-6% of units) coded for c) reward delivery, d) either of the two stimuli, or e) reward omission at one of the two ports (especially S1→R2, i.e., the ipsilateral port). MFC neurons thus carry information about all task events, most prominently about the current response and reward omission.

Foot-shock artifacts precluded measuring neural activity during punishment itself. Instead, we compared firing rates during the pre-stimulus epoch between trials following foot shocks to trials following reward at the same port, reasoning that neural activity might still reflect the outcome experienced shortly before. Indeed, 23% of units (154/664) fired significantly differently in these two situations, more than expected by chance. For comparison, only 9% of units (58/664) exhibited significant differences in firing rate during Condition 2 (contrasting trials following reward to trials following reward omissions; controlling for unequal trial counts, see Methods).

### Pre-stimulus MFC activity tracks the dynamically changing decision criterion

We next asked whether MFC neural firing rates correlated with the animals’ response bias, as quantified by the decision criterion c. We first calculated the decision criterion in non-overlapping blocks of 40 trials for each session, ignoring trials aborted prematurely or without a response. We then correlated these criterion values with the average firing rate during the final 300 ms of the pre-stimulus epoch to avoid contamination by movement (see (Findling et al., 2025). Figure 4A shows example neurons from each of the three investigated MFC subareas. Many neurons exhibited strong positive or negative correlations between their pre-stimulus firing rates and the current decision criterion. Overall, 208/603 (34%) of all correlations passed the conventional significance threshold of 5% (Figure 4B, dark gray bars). However, as demonstrated by (Elber-Dorozko and Loewenstein, 2018), correlations between two autocorrelated time series may be inflated, leading to increased false-positive rates. Were therefore applied the permutation test suggested by these authors (see Methods), which is much more stringent. Based on this analysis, 67/603 (11%) correlations were rendered significant, a significantly greater proportion than expected by chance (p<10^−8^, binomial test). Even under this very conservative test, a subset of MFC neurons thus showed pre-stimulus firing rates that tracked ongoing changes in the decision criterion. The proportion of criterion-correlated units did not vary significantly across the three MFC subareas (p=0.44, Χ^2^ test, Figure 4C).

**Figure 4.**
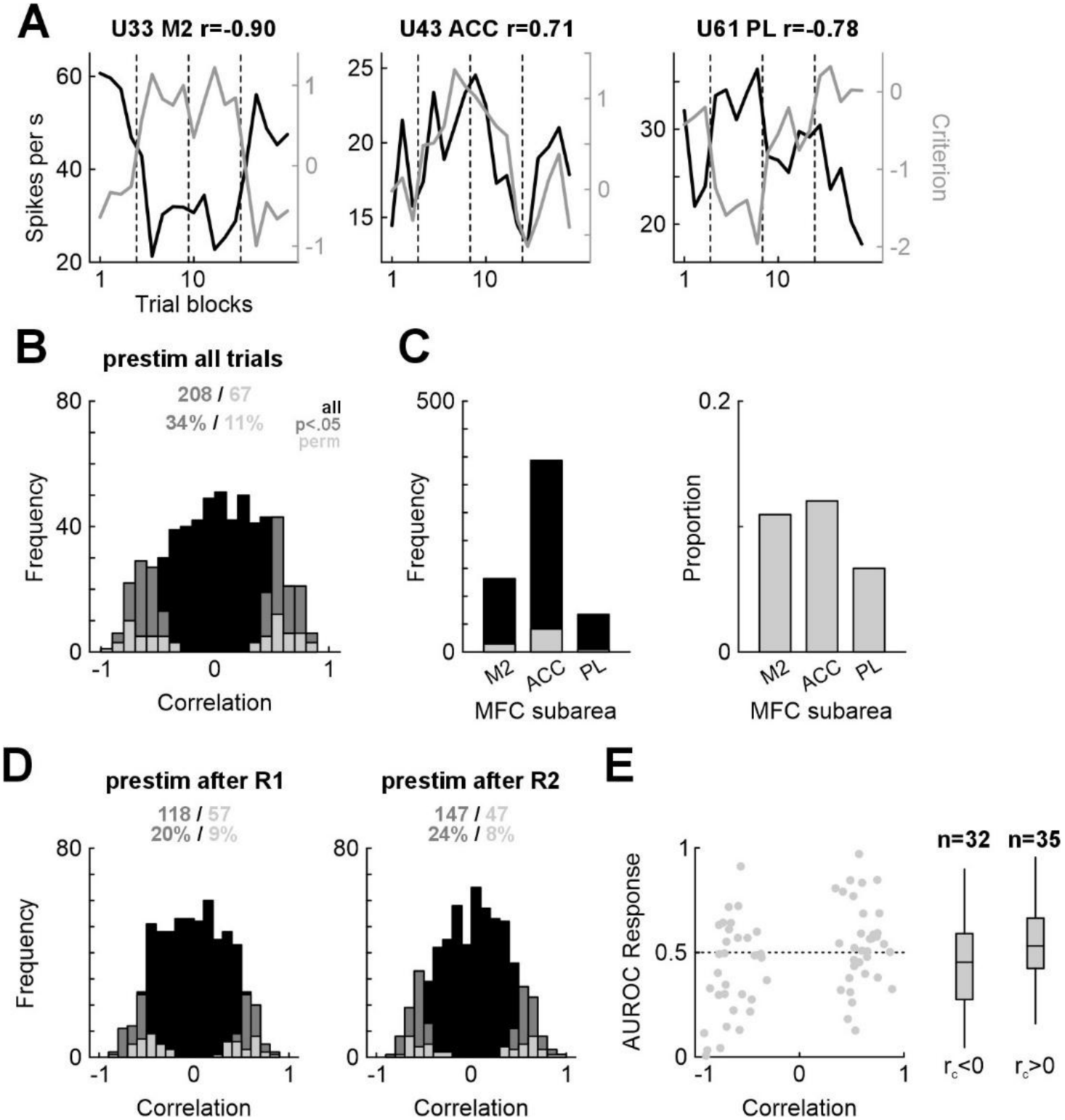
MFC firing rates during the pre-stimulus epoch correlate with the decision criterion. A) Firing rates of three example neurons during the final 300 ms of the pre-stimulus epoch (black) and the decision criterion in the same session (gray), both computed over the same blocks of 40 trials. B) Distribution of correlation coefficients (r_c_) between firing rates and decision criteria for all 673 recorded units (black). Dark gray bars: units with conventional p<0.05; light gray bars: units that also passed the 5% significance threshold of the permutation test. C) Absolute (left) and relative (right) frequencies of units with significant correlations in B, split by brain area. D) Left, as in B, but restricted to trials following R1. Right, as in the left panel, but restricted to trials following R2. E) Scatterplot of r_c_ against the choice-direction AUROC (response epoch) for n=67 units which turned out significant with the permutation test. Right, boxplots for units with negative and positive r_c_ values (n=32 and n=35, respectively).

As shown above, the previous response influenced the activity of many neurons well into the next trial, including the mandatory 400-ms pre-stimulus epoch (Figure 3B). We therefore tested, in two analyses, whether pre-stimulus firing reflects the preceding return movement from the choice port to the center port rather than the criterion itself.

First, we calculated correlations between neural activity and criterion separately for trials that followed either R1 or R2 and found that 57 and 47 units still exhibited significant correlations, respectively (Figure 4D). These corresponded to 9% and 8% of units and exceeded the 5% expected by chance (R1, p<10^−5^; R2, p=0.002; note that this is a highly conservative estimate because of the permutation test, see Methods). Criterion-related firing thus cannot be attributed solely to the preceding response and return movement.

Second, we asked whether the 67 criterion-tracking units were particularly likely to encode choice direction during the response epoch. We found that 34 of the 67 units (51%) significantly encoded response direction, similar to the overall percentage of 46% in the entire MFC sample (binomial test, p=0.26; Figure 4E). Criterion-correlated neurons were therefore not more likely than other MFC neurons to be response-direction-selective. The 67 putative criterion-encoding units also exhibited a broad range of choice-direction AUROC values, from 0.01 to 0.97. The two subpopulations of criterion encoders correlating negatively or positively with the criterion showed very similar distributions of response-direction preferences (median AUROCs 0.44 and 0.52, respectively). Criterion-related activity was thus not systematically linked to a neuron’s response-direction preference.

In sum, we conclude that a subset of MFC units represents the decision criterion during the pre-stimulus epoch and that this representation does not arise solely as a result of the preceding return movement or a general preference for one response direction.

### Inactivation of MFC reduces discrimination performance and attenuates punishment-induced response bias

If MFC contributes to adaptive criterion adjustment, transient inactivation should impair the animals’ ability to shift response bias following changes in reward contingencies. To test this, rats received bilateral guide cannulas for intracerebral infusions (Experiment 3). Post-mortem histology confirmed that cannula tips were consistently located in MFC of both hemispheres (Figure 5A). Before testing, we inactivated MFC by infusing the GABA-A receptor agonist muscimol. In Experiment 3A, animals were confronted with four consecutive conditions with changing reward probabilities; in Experiment 3B, they additionally received foot-shock punishment for incorrect responses at the choice port associated with higher reward probability in Condition 3 (procedures shown schematically in Figure 5B). In Experiment 3B, reward and punishment thus biased the animals in opposite directions in Condition 3.

**Figure 5.**
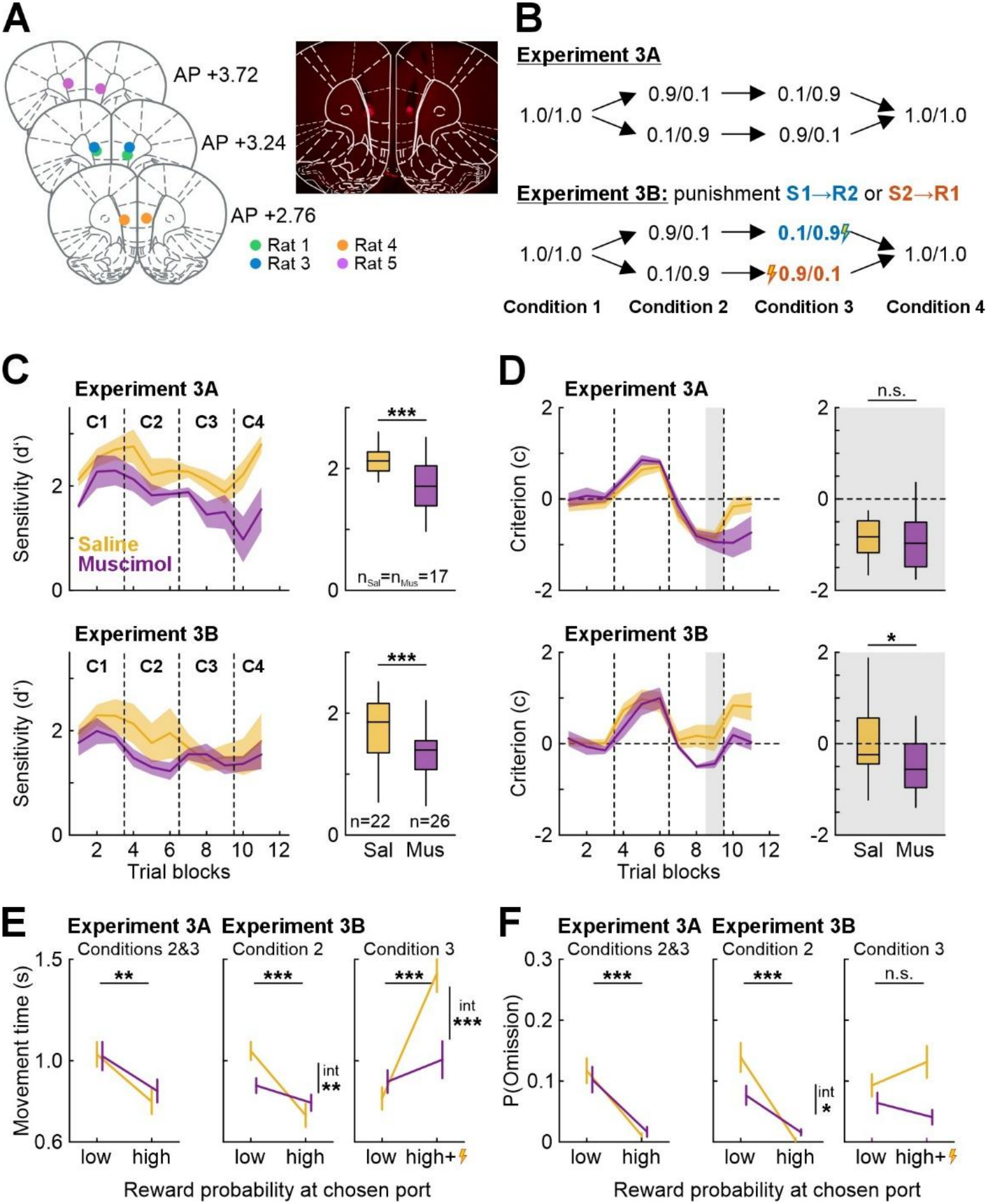
Effects of transient MFC inactivation on task performance (Experiment 3). A) Coronal brain sections showing the locations of cannula tips for each subject. Atlas illustrations were adapted from (Paxinos and Watson, 2013). Right, representative fluorescence image of a brain slice showing cannula tracks; the tips of the infusion cannulas are marked by the spread of Evans Blue dye injected before perfusion. B) Flow chart illustrating the session structures of the two pharmacology experiments. Conventions as in Figure 1C. C) Effects of MFC inactivation on sensitivity in Experiment 3A and 3B (upper and lower row, respectively). Left: sensitivity (d’) over consecutive blocks of 40 trials and averaged across all sessions, separately for saline and muscimol. Shading represents SEM. Right: boxplots of whole-session d’ values in Experiments 3A and 3B. Data from Condition 4 were not analyzed, and some sessions were stopped after Condition 3. Asterisks indicate significant effects of drug (n.s., not significant); numbers of sessions are given in the panels. D) As in C, but for the criterion. Boxplots refer to the gray shaded area in the line plots (last block of Condition 3). E) Movement times in both experiments as a function of reward probability at the chosen port (low/high = 0.1/0.9) and risk of punishment, computed over the last 80 trials of each condition, separately for correct responses to the low- and high-reward ports. int, interaction effect. F) As in E, but for response omissions (fractions for entire conditions).

First, we tested whether MFC inactivation affects sensitivity and criterion (Figure 5CD). Perceptual sensitivity (d’) was significantly reduced by MFC inactivation in both Experiments 3A and 3B (3A: LME, t(32)=3.4, p=0.002; 3B: LME, t(46)=3.8, p<10^−3^). In Experiment 3A, the decision criterion c varied systematically across conditions according to the assigned reward probabilities (main effect of reward during the last 40 trials of each condition, LME, t(99)=16.4, p<10^−29^); however, criterion values did not differ significantly between saline and muscimol at the end of conditions 2 and 3 (main effect of drug, LME, Condition 2: t(32)=0.7, p=0.52, Condition 3: t(32)=0.6, p=0.58; Figure 5D, gray shading in upper panels).

In Experiment 3B, the addition of punishment in Condition 3 expectedly biased choices, as indicated by significant main effects of both reward and punishment on the decision criterion (LME, t(139)=8.7, p<10^−14^ and t(139)=5.0, p<10^−5^, respectively). Although no main effect of drug was observed (LME, t(139)=0.4, p=0.71), there was a significant interaction between drug and punishment (LME, t(139)=2.2, p=0.026). Post-hoc comparison of criterion values during the last 40 trials of this condition revealed a significant effect of drug (LME, t(46)=2.4, p=0.023; Figure 5D, gray shading in lower panels), indicating that MFC inactivation attenuated the punishment-induced shift in response bias observed in control sessions.

Overall, MFC inactivation reduced perceptual sensitivity across conditions but selectively disrupted the additional criterion adjustment elicited by punishment, while leaving reward-driven criterion shifts intact.

### Inactivation of MFC blunts the effect of punishment on movement times and response omissions

We first checked for unspecific motor effects of muscimol by analyzing movement times in Condition 1. There was no main effect of drug (LME, p>0.05 in both experiments), arguing against a general motor deficit.

In Experiment 3A, responses toward the port associated with higher reward probability were significantly faster than those toward the other port (LME, t(127)=3.0, p=0.003), but there was no significant effect of MFC inactivation on movement times in general (main effect of drug, LME, t(127)=0.1, p=0.89, data collapsed across conditions 2 and 3; Figure 5E, left panel).

In Experiment 3B, movement times were again shorter for high- than for low-reward responses (in Condition 2 in which reward was asymmetric but no punishment was employed: LME, t(92)=6.2, p<10^−7^; Figure 5E, middle panel). However, there was also a significant main effect of drug (LME, t(92)=2.7, p=0.008) and a significant interaction between drug and reward probability (LME, t(92)=3.1, p=0.003), resulting from a weakening of the general effect of reward probability on movement times under muscimol and indicating that MFC inactivation blunted the reward-dependent modulation of movement times.

When punishment was introduced in Condition 3 for incorrect responses at the high-reward port, the pattern reversed: now, animals moved faster towards the low-reward, unpunished port than towards the high-reward, punished port (LME, main effect of reward probability: t(90)=7.0, p<10^−9^; Figure 5E, right panel). There was also a significant main effect of drug (LME, t(90)=4.4, p < 10^−4^) as well as a significant interaction between drug and reward probability (LME, t(90)=4.0, p<10^−3^). Specifically, this punishment-induced slowing was more pronounced under saline than under muscimol, whereas movement times towards the low-reward, unpunished port were similar across drug conditions. In sum, MFC inactivation blunted the modulation of movement times by both reward probability and punishment.

Response omissions were influenced by reward asymmetry, punishment, and MFC inactivation similarly to movement times (Figure 5F). In conditions with asymmetric reward probabilities but no punishment (Conditions 2 and 3 in Experiment 3A, Condition 2 in Experiment 3B), response omissions were more frequent on low-reward than high-reward trials (Figure 5F; Experiment 3A: LME, t(132)=5.0, p<10^−5^; Experiment 3B: LME, t(92)=6.8, p<10^−9^). In Experiment 3A, neither a significant main effect of drug nor a significant interaction of drug and reward probabilities were observed (LME, t(132)=0.7, p=0.49 and t(132)=0.7, p=0.49, respectively). In Experiment 3B, however, both the main effect of drug (LME, t(92)=3.0, p=0.003) as well as the interaction between drug and reward probability (LME, t(92)=2.6, p=0.012) were significant, indicating that MFC inactivation reduced the reward-dependent difference in response omission rates between low- and high-reward stimulus trials (Figure 5F, middle panel). When punishment was introduced for incorrect responses at the high-reward port during Condition 3, the reward-dependent difference in omission rates and the drug-related effects observed in Condition 2 were no longer significant (all LME p>0.1; Figure 5F, right panel), indicating that punishment weakened the influence of reward probability on response omissions.

In sum, reward and punishment influenced behavior on multiple levels, affecting choice bias, movement times, and the probability of omitting a response. MFC inactivation did not cause a general slowing of behavior. Instead, in Experiment 3B, it attenuated the reward-dependent modulation of movement times and response omissions, as well as the punishment-associated slowing of movements under saline. Together with the criterion effects, these findings indicate that MFC broadly contributes to the flexible adjustment of behavior as choice consequences change.

### A signal detection theory-based criterion-learning model captures the effects of MFC inactivation

So far, our main findings are: 1) MFC neurons do not differentiate the auditory stimuli; instead, they 2) represent the current and immediately preceding choice, 3) track the current response bias of the animal, as quantified by the decision criterion, and 4) signal stimulus, response, and reward during the outcome epoch. Moreover, MFC inactivation 5) decreases sensitivity (d’), 6) reduces the effects of unequal reward probabilities on movement speed and response omissions but not on criterion, and 7) blunts the effects of punishment on response bias and movement time.

To integrate these findings, we adopted a signal detection theory-based criterion learning model which we have investigated extensively in previous studies (Stüttgen et al., 2013, 2024; Stoilova et al., 2020; Vandevelde et al., 2023; de la Cuesta-Ferrer et al., 2025; Koß et al., 2025, 2027) and augmented it to include learning from punishment. The model is illustrated in Figure 6A and described in detail in Methods. On each trial, the model compares a noisy sensory sample x with the criterion c: if x>c, the observer classifies the sample as S2 (and emits R2); if x<c, as S1 (and emits R1).

**Figure 6.**
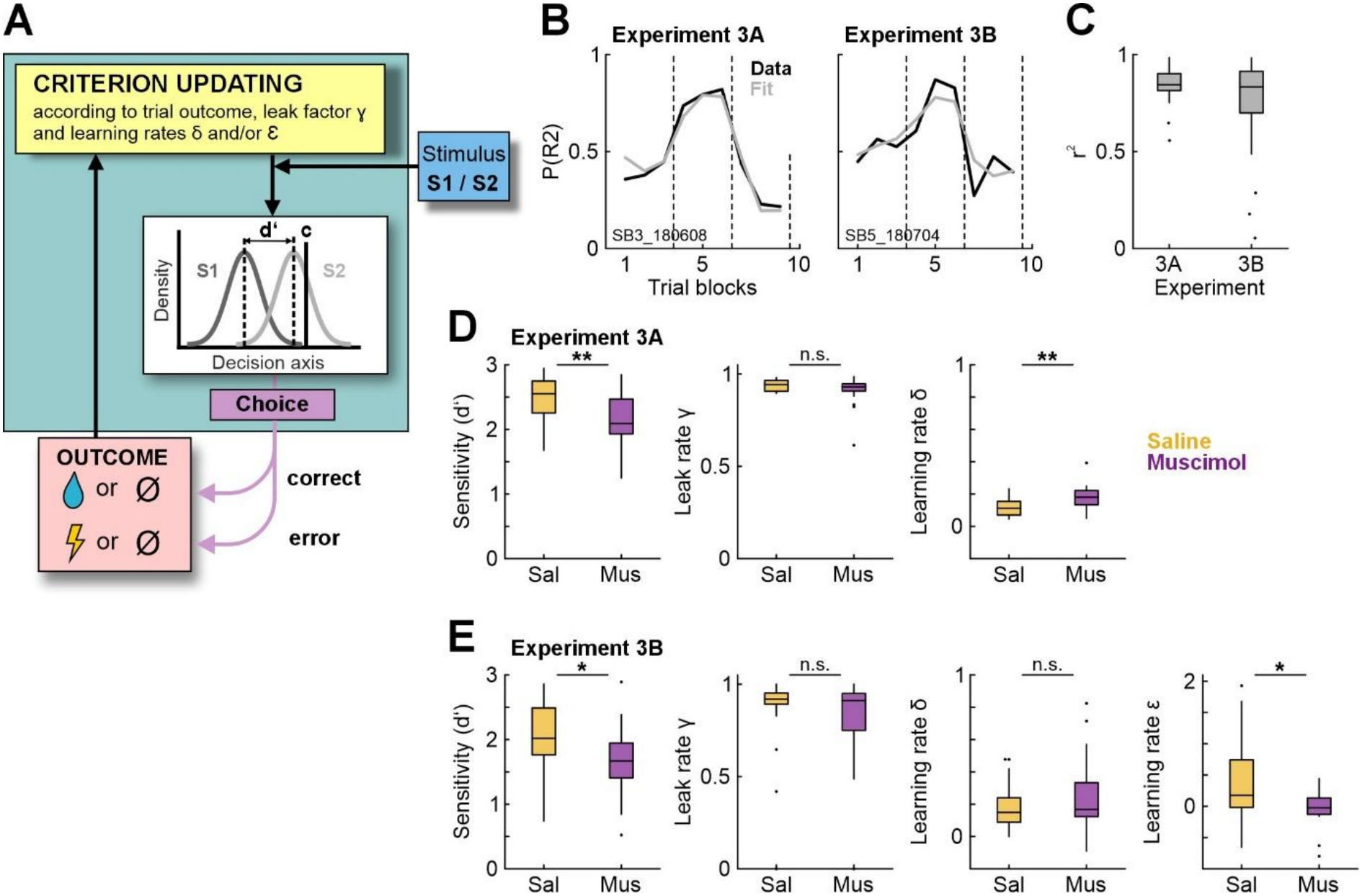
Model-based analysis of behavioral data from Experiment 3. A) Schematic of the computational model. The teal box indicates the model’s internal processes. See Methods for details. B) Example model fits (gray) to the data (black) of a session from Experiment 3A (left) and from Experiment 3B (right). Both sessions were run with saline. C) Boxplots of coefficients of determination (r²) for all sessions and both experiments. D) Fitted values of d’, γ, and δ for Experiment 3A (all sessions), shown as boxplots for saline (yellow) and muscimol (purple). Asterisks indicate significant main effects of drug. E) Same as D, but for Experiment 3B, including the punishment learning rate ε.

In standard SDT, the decision criterion for an observer in a given experiment is fixed. However, as we and others have demonstrated, animals dynamically adjust their criterion in response to changing reward and punishment contingencies. To allow for criterion learning, our model assumes that the criterion c in trial t, c(t), is updated according to the following rule:

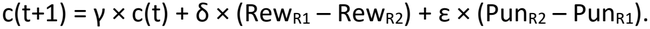

γ is a leak rate and determines how quickly the criterion decays towards 0. δ is a learning parameter for rewards – after a reward following R1 (Rew_R1_=1 and Rew_R2_=0), the criterion is incremented by δ, making R1 more likely to occur on the next trial; after a reward following R2 (Rew_R1_=0 and Rew_R2_=1), the criterion is decremented by δ, making R2 more likely. Lastly, ε is the learning parameter for punishment and determines the magnitude of the criterion shift following a punished response. After a punished R1 response (Pun_R1_=1 and Pun_R2_=0), the criterion decreases by ε, making R1 less likely on the next trial (vice versa after a punished R2 response).

Overall, the model fits closely captured the observed choice data in both Experiments 3A and 3B. Figure 6B shows the fits to two example sessions, Figure 6C shows the distributions of r^2^ values (indicating goodness of fit) across all sessions, separately for Experiments 3A and 3B. In both experiments, fitted d’ values were lower in muscimol than in saline sessions (3A: LME, t(32)=2.8, p=0.009; 3B: t(45)=2.5, p=0.018; Figure 6DE, left panels), whereas the leak rate γ was unaffected by drug administration (3A: LME, t(32)=1.6, p=0.11; 3B: t(45)=0.4, p=0.71; Figure 6DE, middle panels). In Experiment 3A, the reward learning rate δ was larger under muscimol than saline (LME, t(32)=2.8, p=0.0097), whereas no significant effect was observed in Experiment 3B (LME, t(45)=1.2, p=0.24). In this experiment however, the punishment learning rate parameter ε was significantly decreased under muscimol (Experiment 3B, LME, t(45)=2.5, p=0.016), down to a median value of -0.02. MFC inactivation was thus associated with distinct changes in model parameters: reduced sensitivity, a larger reward learning rate in Experiment 3A, and an almost abolished influence of punishment on criterion updating in Experiment 3B.

### Linking pharmacological effects to electrophysiological findings through simulations

MFC inactivation reduced discrimination performance as indexed by d′ (Figure 5C), and the fitted d′ of our criterion learning model was reduced accordingly. In SDT, d′ is independent of response bias and is conventionally interpreted as an observer’s ability to distinguish two stimuli. This seems at odds with our finding that MFC neurons do not differentiate the stimuli: how can discrimination performance be impaired when the inactivated area shows no evidence of stimulus coding? We propose that the reduced d′ reflects impaired response selection rather than impaired sensory discrimination.

First, note that d’ is a) a theoretical quantity, namely the degree to which an observer can discriminate between two stimuli, and b) a measure of discrimination performance calculated from behavioral data. The distinction matters: if a rat can perfectly discriminate between two stimuli (i.e., d’=∞), but fails to select the proper response to indicate this, then d’ calculated from the behavioral data will underestimate the true perceptual sensitivity of the animal. A reduction in d’ may therefore arise from an impairment in response selection – a function for which MFC is considered to be essential (St. Onge and Floresco, 2010; Jo and Mizumori, 2016; Hervig et al., 2020; Brockett et al., 2022), and which is reinforced by prominent representation of ongoing choices in MFC neurons (Figure 3). In our model, responses are selected by comparing sensory evidence to a variable decision criterion; therefore, a reduction in discrimination performance can result from a noisy representation of the criterion.

To that end, we need to distinguish between three types of d’, 1) true d’ (the d’ value used for simulations, representing the observer’s true sensitivity), 2) measured d’ (the d’ value calculated from simulated data) and 3) fitted d’ (the d’ value obtained from a model fit to the simulated data; see Figure 7A for an overview of our approach).

**Figure 7.**
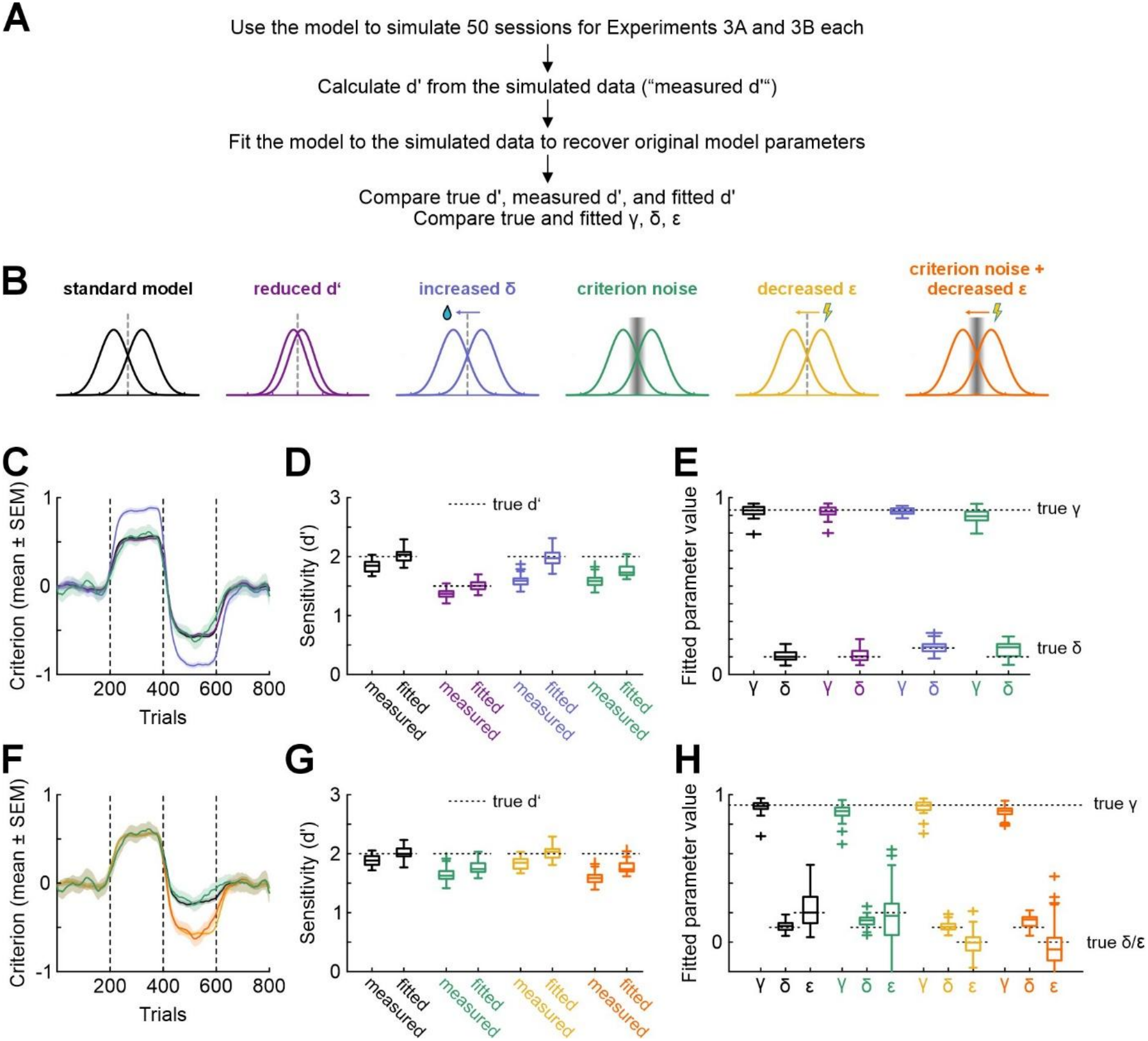
Forward model simulations for Experiments 3A and 3B. A) Flow chart of our simulation and fitting approach. B) Illustration of the investigated model versions. C–E) Simulation results for Experiment 3A. C) Criterion trajectory (mean ± SEM from 50 simulations), smoothed using moving averages over 40 trials. Results from four different model versions are shown: 1) standard model with d’=2, γ=0.93, δ=0.10, ε=0.2 (black; these values closely match the medians of the fitted parameters in Figure 6), 2) model with d’ reduced to 1.5 (lilac), 3) model with criterion noise (green), 4) model with increased learning rate δ=0.15 (blue). D) Distributions of d’ measured from the simulated data and recovered by fitting the model, separately for each of the four forward models. Horizontal dotted lines represent true d’, i.e., the d’ of the respective forward model. E) Same as in D, but for model parameters γ and δ. F–H) Simulation results for Experiment 3B. Conventions as in C–E, but showing the standard model (black), criterion noise (green), decreased ε (yellow), and criterion noise combined with decreased ε (orange); H also shows the fitted punishment learning rate ε.

Our SDT-based model assumes that response selection is guided by a comparison between sensory evidence and the current criterion. There are multiple ways in which response selection might be impaired in this setting – for example, an inability to retrieve the sensory evidence or the criterion value, or to perform the comparison between the two. We implemented a response selection deficit by randomly perturbing the criterion value on each trial (‘criterion noise’; see Methods for details). This perturbed criterion value is used both for the perceptual decision as well as for updating.

We ran simulations of the model, using contingency changes as in Experiments 3A and 3B, to assess the effect of a noisy criterion representation on perceptual discrimination performance and criterion learning, and compared this with the effect of a decrease in the model d’. We also assessed the individual and combined effects of changed learning rates, as revealed by the model fits (increase of reward learning parameter δ and decrease of punishment learning parameter ε to zero; see Figure 7B for an illustration of investigated mechanisms).

For both Experiment 3A and 3B, forward simulations of the standard model (featuring typical parameter values of d’=2, δ=0.1, and ε=0.2) generated criterion trajectories similar to those of the animals (compare black curves in Figure 7CF to Figure 5D). Fitting the model to the simulated data successfully recovered its input parameters (Figure 7DEGH), confirming that the fitting procedure is reliable.

An isolated reduction of true d’ from 2 to 1.5 very slightly decreased the steady-state criterion (Figure 7C, lilac) as well as measured and fitted d’ but had no effects on γ or δ. An increase in the model’s learning rate δ reduced measured, but not fitted, d’, while at the same time drastically increasing steady-state criterion to a much larger extent than seen in the data (compare blue curve in Figure 7C to Figure 5D). Adding criterion noise made the criterion more variable and reduced both measured and fitted d’ (Figure 7C, green). Criterion noise also increased the fitted learning rate δ. This counterintuitive result arises because the fitted model, unlike the generating model, contains no criterion perturbation: a larger δ increases criterion variability in the fit and thereby accounts for the variability produced by the added noise.

Taken together, criterion noise alone can account for all effects of MFC inactivation in the behavioral data of Experiment 3A – reduced (measured and fitted) d’, increased δ in the model fit, without a significant change in the steady-state criterion, so the reduction in d’ after MFC inactivation need not be interpreted as a deficit in stimulus discriminability per se. This interpretation is consistent with our finding that MFC units do not differentiate the stimuli, whereas a subset encodes the changing decision criterion (Figure 4).

In Experiment 3B, MFC inactivation blunted the punishment-induced response bias (Figure 5D). The standard model with ε=0.2 reproduced the saline data well (Figure 7F). Setting ε to 0 abolished the effects of punishment on response bias (Figure 7H) but had no effect on d’ (Figure 7G), unlike the reduction observed in the behavioral data. Neither a reduction in the model d’ nor criterion noise alone could reproduce our behavioral findings. Combining reduced ε with criterion noise, however, qualitatively reproduced the effects of MFC inactivation, including the reduced punishment-induced bias and the reduction in measured d’. (The isolated effects of reduced d’ and increased delta are not shown here but are included in Supplemental Figure 3). Within the set of manipulations tested, criterion noise together with reduced punishment-dependent criterion updating thus provided a parsimonious account of the major behavioral effects of MFC inactivation. No other combination reproduced this pattern.

## Discussion

Adaptive behavior in changing environments requires continuously updating response bias according to previous rewarding and punishing outcomes while maintaining perceptual discrimination. Combining behavior, electrophysiological recordings, pharmacological inactivation, and computational modeling, we identify adaptive criterion updating as a mechanism underlying this process. In addition, our data suggest that MFC is required for criterion updating under punishment and that a subset of MFC neurons represents the evolving decision criterion.

### Adaptive responding under the risk of punishment

While the neural processing of reward has been studied extensively (e.g., (Kravitz and Kreitzer, 2012; Cox and Witten, 2019; Laubach et al., 2021)), comparatively little research has so far been conducted on punishment itself, as opposed to active avoidance and Pavlovian fear conditioning (Seymour et al., 2007; Hu, 2016; Fontes and Shahan, 2021; Bouton and Broomer, 2023; Jean-Richard-dit-Bressel et al., 2024); for classic reviews see (Church, 1963; Azrin and Holz, 1966). Given that punishment can range from mild behavioral suppression (Azrin, 1960; Banks, 1976) to complete cessation of behavior (Appel, 1961; Storms et al., 1962), an important question is whether the observed effects reflect nonspecific suppression or a more selective adjustment to the punishment contingency.

In our task, increasing punishment intensity produced graded shifts in response bias, response-specific changes in omissions and movement times, while perceptual sensitivity remained largely preserved. Animals also received progressively fewer shocks at higher shock intensities, consistent with an adaptive shift away from the punished response. Animals thus adapted specifically to the punishment contingency rather than simply reducing overall responding. The data also show that animals factored in both positive and negative choice consequences for their perceptual decisions.

Our inactivation findings implicate the MFC in punishment-dependent behavioral adjustment. Because of shock-related electrical artifacts, we could not analyze punishment-evoked neural activity in this study, but previous studies showed that MFC neuronal firing rates are modulated by punishment risk during reward-seeking (Park and Moghaddam, 2017), and that foot shock produces a sharp calcium response in MFC (Jacobs and Moghaddam, 2020; Jacobs et al., 2022). Moreover, MFC inactivation affects risky decision-making in a context-dependent manner when punishment contingencies change (Orsini et al., 2018).

Since the medial prefrontal cortex has also been implicated in the processing of pain (Ong et al., 2019), one may ask whether MFC inactivation acted by reducing shock-induced pain. In earlier work, however, we could not find evidence for altered pain sensation after MFC inactivation (Stoilova et al., 2019); other studies have yielded diverging results (Wang et al., 2015a; Geng et al., 2016). Because the experience of pain also has emotional aspects (Liebeskind and Paul, 1977), it is possible that MFC inactivation reduces the aversiveness or negative valuation associated with pain rather than the pain sensation itself. A third possibility is that neither pain nor the emotional stress response is affected, but that animals are impaired in reacting to these events. Supporting this interpretation, we found that the effect of asymmetric reward probabilities on movement times – slower responding towards the low-reward port – was significantly reduced by MFC inactivation in Experiment 3B. MFC inactivation may thus affect reactions to negative outcomes more generally, be they punishment or reward omission. These alternative explanations could be distinguished by comparing the effects of MFC inactivation on response bias induced by non-painful punishers such as air puffs, timeouts, or conditioned punishers (Jean-Richard-Dit-Bressel et al., 2018; Jean-Richard-dit-Bressel et al., 2024).

### Response coding rather than stimulus coding in MFC

Several authors have reported stimulus-related neural responses in MFC, especially when the stimuli were behaviorally relevant. For example, (Casado-Román et al., 2020) found that MFC neurons responded to auditory stimuli only when they occurred infrequently in an oddball paradigm, and (Le Merre et al., 2018) described short-latency LFP and unit responses to whisker stimulation only after animals had mastered a tactile detection task (see (Peters et al., 2022) and (Otis et al., 2017) for similar observations).

Whether MFC neurons respond to the sensory stimuli at all is a different question from whether they differentiate between the stimuli. The latter was clearly not the case in our data. Because we chose the auditory stimuli such that our rats made classification errors in a substantial number of trials, we could disentangle the neural coding of stimulus and response. Multiple regression analysis failed to reveal a unique contribution of stimulus identity to variability in neural firing, as only about 5% of neurons showed significant semipartial correlations for the stimulus factor, close to the proportion expected by chance at an α level of 0.05 (Figure 3). These analyses were based on firing rates estimated from more than 100 trials, providing sufficient statistical power. Although the stimuli were quite similar – white noise bursts of overlapping frequency bands –, animals discriminated between them correctly in approximately 80% of trials, requiring a substantial degree of separation between the neuronal stimulus representations. Further support that MFC activity was tied to the chosen response rather than to the stimulus itself came from error trials. When the same stimuli were followed by the alternative response, neuronal selectivity shifted accordingly. Firing-rate differences thus reflected the animals’ choices rather than stimulus identity.

These findings can be reconciled by positing that MFC neurons in trained animals may indeed show short-latency responses to sensory stimuli, but only insofar as these stimuli require different actions. In fact, MFC neurons may signal the required action rather than the instructive stimulus itself, irrespective of whether that action is eventually executed (Peters et al., 2022). Since MFC neurons also showed strong encoding of the action, our multiple regression analysis would not necessarily distinguish an “action command” from activity associated with “action execution”. Under this interpretation, the same response would be represented by the same MFC ensemble, regardless of the preceding stimulus or whether the response was correct or incorrect. The temporal profile of response-related activity provides further support for this interpretation: in M2 and ACC, neural discrimination emerged already during stimulus presentation, before animals were permitted to initiate the response. Such early differentiation points to a role of MFC in action selection or preparation rather than merely reflecting response execution. Moreover, response-related activity extended into the pre-outcome epoch, after movement had ceased. Together with its early emergence, this gives response coding a temporal span from before movement onset to after movement completion, which is difficult to reconcile with a purely movement-execution account. Likewise, previous studies suggest that MFC activity represents stimulus-cued information relevant for initiating or withholding actions, rather than sensory stimulus identity itself (Moorman and Aston-Jones, 2015; Madangopal et al., 2025).

In sum, MFC activity is more closely related to the selection and representation of actions than to the sensory representation of the stimuli. We propose that the inactivation-induced reduction of discrimination performance (Figure 5C) should not be interpreted as a sensory deficit, but rather as a deficit in response selection, which our modeling suggests arises from criterion noise.

### Decision criterion representation and updating in MFC

A subset of MFC neurons maintained a representation of the decision criterion that could not be explained by the immediately preceding response alone (Figure 4). Although only 11% of MFC neurons showed significant criterion correlations, we believe that this proportion underestimates the degree to which the criterion is represented in MFC because of the highly conservative permutation test (see Methods). The similar prevalence of criterion-correlated neurons across M2, ACC, and PL suggests that criterion-related signals are distributed across MFC rather than confined to a single subregion. Similarly, (Mochol et al., 2021) found that pre-stimulus neuronal activity in monkey prefrontal cortex represents history-dependent choice bias before and during sensory evidence processing, although these authors did not systematically manipulate reward contingencies. In contrast, we found no evidence for criterion coding in auditory cortex (Stoilova et al., 2020), so one might speculate that criterion coding is more prevalent in frontal cortical regions than elsewhere.

Criterion coding could not simply be reduced to persistent response coding (Figure 4B). First, criterion coding persisted when restricting the analysis to trials following either R1 or R2 (Figure 4D). Second, criterion-coding neurons were not more likely than other MFC neurons to encode response direction. Third, the sign of criterion coding was not systematically tied to a particular response, as both positively and negatively criterion-correlated neurons showed a broad range of response-direction preferences (Figure 4E). Finally, criterion-related activity was present before stimulus onset, so criterion information could be combined with incoming sensory evidence to make a choice.

The decision criterion is affected by rewards and punishments associated with the two actions and accordingly reflects their relative value. In reinforcement learning models of adaptive choice, subjects are assumed to track the expected value of each action (“action value” or Q-value) based on reward history and to select choices based on the difference between action values, ΔQ (e.g., (Samejima et al., 2005; Ito and Doya, 2009; Sul et al., 2010)). Representations of ΔQ have been found in multiple brain areas, including MFC (Bari et al., 2019; Shin et al., 2021). In SDT models for perceptual decision making, the criterion plays a role similar to ΔQ. In our task, the criterion reflects not only expected reward but also expected punishment and therefore provides a common decision variable in which positive and negative consequences jointly determine the relative value of the two response options. In fact, a recently proposed RL model that incorporates sensory uncertainty (Lak et al., 2020a, 2020b), adapted to learn from punishment, fitted our behavioral data reasonably well, and we found that criterion and ΔQ were highly correlated across trials within individual sessions (MCS, unpublished observations).

One possible functional role of the criterion representation is to support response selection – in terms of our model, to provide the criterion value to perform the comparison with the current sensory evidence. Our simulations suggest that MFC inactivation adds noise to this comparison process and thereby reduces discrimination performance, in agreement with response-selection accounts of MFC function (Euston et al., 2012; Moorman et al., 2015).

At the same time, criterion updating was affected, as reflected in a reduction of the learning rate ε and a blunted effect of punishment on criterion shifts (as already discussed). In contrast, reward-dependent criterion shifts were not clearly affected in Experiment 3A. The reward learning rate δ was increased in that experiment but not in Experiment 3B, and our simulations show that an increased δ can result indirectly from criterion noise. In sum, these observations suggest that MFC is more heavily involved in criterion updating from aversive than appetitive events. In line with this hypothesis, we found relatively few neurons that selectively responded to reward presentation (Figure 3EF), and while we could not measure neural firing rates during shock administration because of electrical artifacts, other authors have shown that foot-shock punishment elicits very strong calcium transients in fiber photometry recordings (Jacobs and Moghaddam, 2020; Jacobs et al., 2022). We therefore caution against interpreting the increased δ in Experiment 3A as a direct demonstration of increased learning from rewards. That said, increased learning from recent outcomes after MFC disruption has been reported before in reversal-learning tasks, including improved visual reversal learning (Hervig et al., 2020) and enhanced probabilistic, but not deterministic, reversal learning (Dalton et al., 2016).

Taken together, our results reinforce the notion that MFC is a crucial hub for behavioral flexibility, as pointed out previously (Ragozzino, 2007), extend its role to perceptual choices under the risk of punishment, and propose a mechanistic interpretation of MFC function within an established SDT-based computational framework (Stüttgen et al., 2013, 2024; de la Cuesta-Ferrer et al., 2025; Koß et al., 2027). Specifically, the present findings suggest that MFC contributes not only to representing the current decision criterion for perceptual decision-making, but also to determining how strongly punishment shapes its subsequent adjustment.

## Data availability statement

Part of the analysis code is already published. The data and other code will be made available upon informal request.

## Acknowledgements

Data collection and analysis as well as preparation of this manuscript was supported by grants from the Deutsche Forschungsgemeinschaft to M.C.S. and F.J. (project IDs 424828846 and 543128862). The funders had no role in study design, data collection and analysis, decision to publish, or preparation of the manuscript. The authors would like to thank their present and previous lab members for their comments on an earlier version of the manuscript.

## Footnotes

1 Note that some authors use the term “punishment” more broadly to refer to an aversive stimulus in Pavlovian conditioning, as pointed out by Yee et al., 2022.

## Supplemental figure legends

**Supplemental Figure 1.**
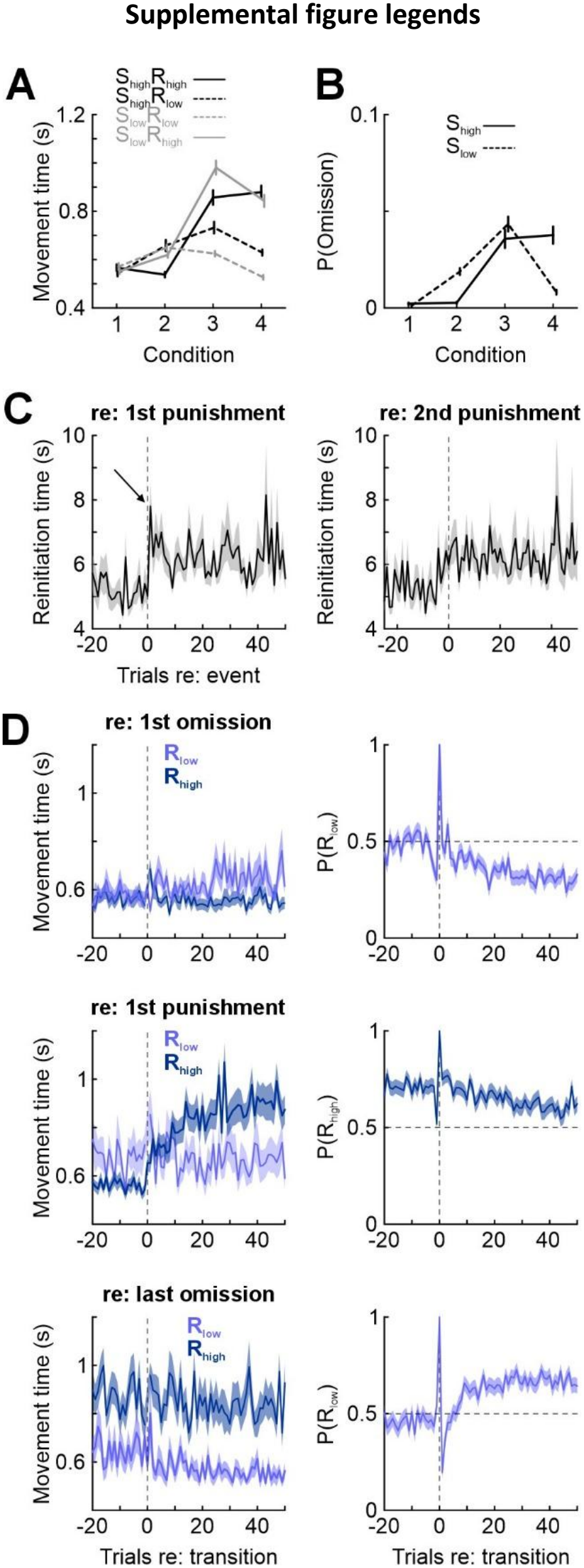
Movement times and response omissions in Experiment 2 (electrophysiology). A) Average movement times ±SEM for each of four different stimulus-response combinations for each experimental condition (computed over the last 80 trials). R_high_ denotes the response which had a reward probability of 1.0 for correct responses throughout the session (dark blue); R_low_ (light blue) denotes the response whose reward probability was reduced to 0.1 in Conditions 2 and 3. S_high_ denotes the stimulus associated with R_high_, and S_low_ denotes the stimulus associated with R_low_. Thus, correct responses are S_high_R_high_ and S_low_R_low_. LME analysis showed no significant effects of stimulus, response, or their interaction in Condition 1 (baseline). In the other three conditions, all three effects were significant (all p<0.05). B) Probability of a response omission (means and SEMs) for each condition, separately for S_high_ and S_low_ trials. For S_high_, P(omission) was significantly increased in Conditions 3 and 4 relative to Condition 1 (LME with df=568, both p-values <10^−13^). For S_low_, P(omission) was significantly increased in Conditions 2, 3, and 4 (LME with df=568, all p-values <10^−8^). Additionally, means for S_high_ and S_low_ differed significantly in Conditions 2 and 4 (LME with df=284, both p<10^−10^) but not in Conditions 1 and 3 (both p>0.15). C) Reinitiation times (i.e., time between consecutive trial onsets) relative to the first (left) or second (right) foot-shock punishment, averaged over all behavioral sessions. D) Movement times (left column) and response probabilities (right column) relative to the first reward omission (top row), the first punishment (middle row), and the last reward omission (bottom row).

**Supplemental Figure 2.**
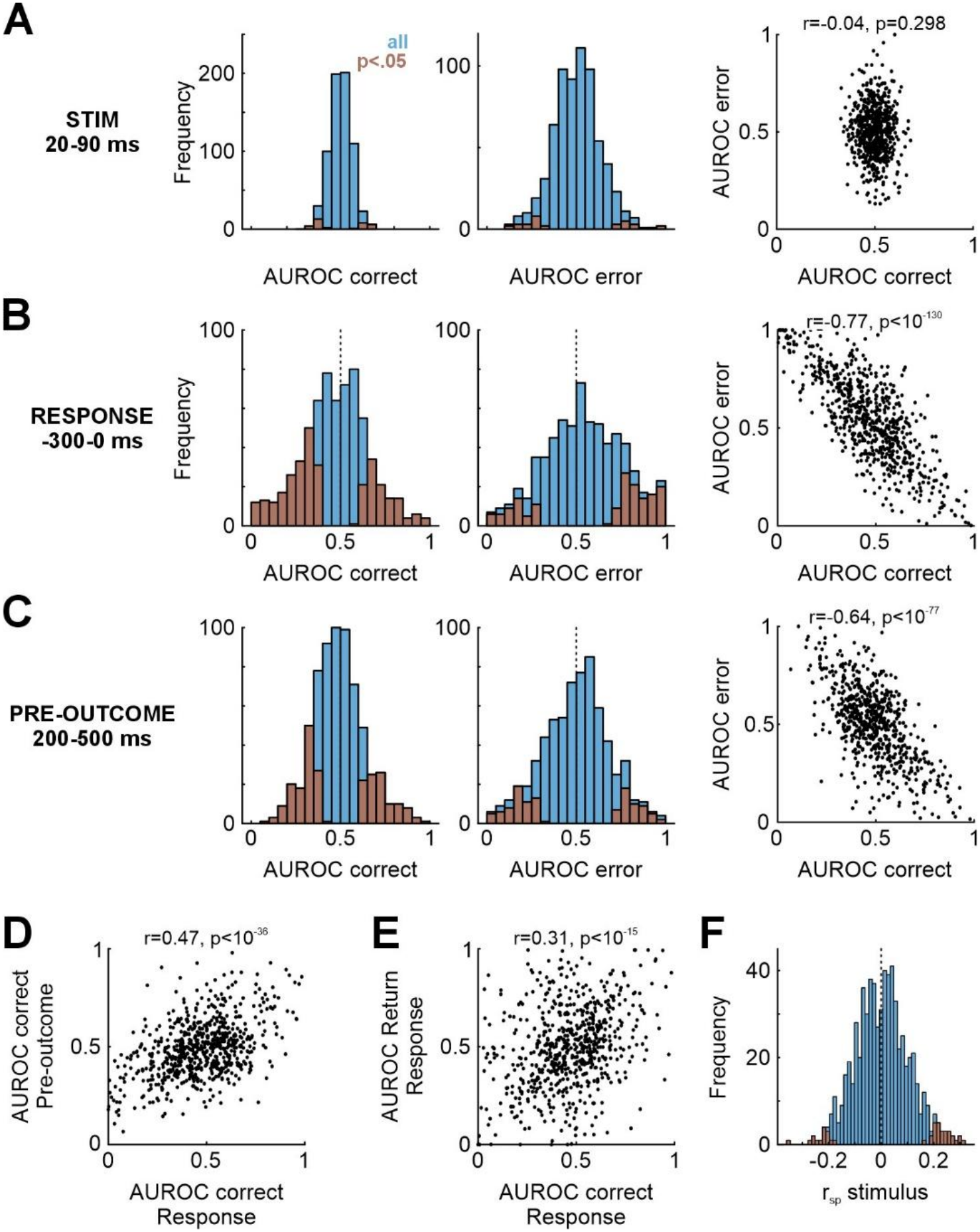
Representation of stimulus identity, response, and reward expectation in Experiment 2. A) Left, frequency histogram of AUROC values for all 673 units, comparing spike count distributions from +20 to +90 ms relative to stimulus onset (correct trials only). AUROC values larger than 0.5 imply higher spike counts for S2→R2 than S1→R1. Blue: all units; red: significant units only (Wilcoxon rank-sum test, p<0.05). Middle, same as left, but for error trials. Right, scatter plot of AUROC values for correct and error trials. B) Same as A, but for spike counts during response execution (−300 to 0 ms relative to side pokes). C) Same as A, but for spike counts during the pre-outcome epoch. D) Scatter plot of AUROC values for spike counts during the response epoch and the pre-outcome epoch (correct trials only). E) Same as D, but for spike counts during the response epoch and the return from the opposite choice port. F) Frequency histogram of the semipartial correlation coefficients for the factor stimulus identity.

**Supplemental Figure 3.**
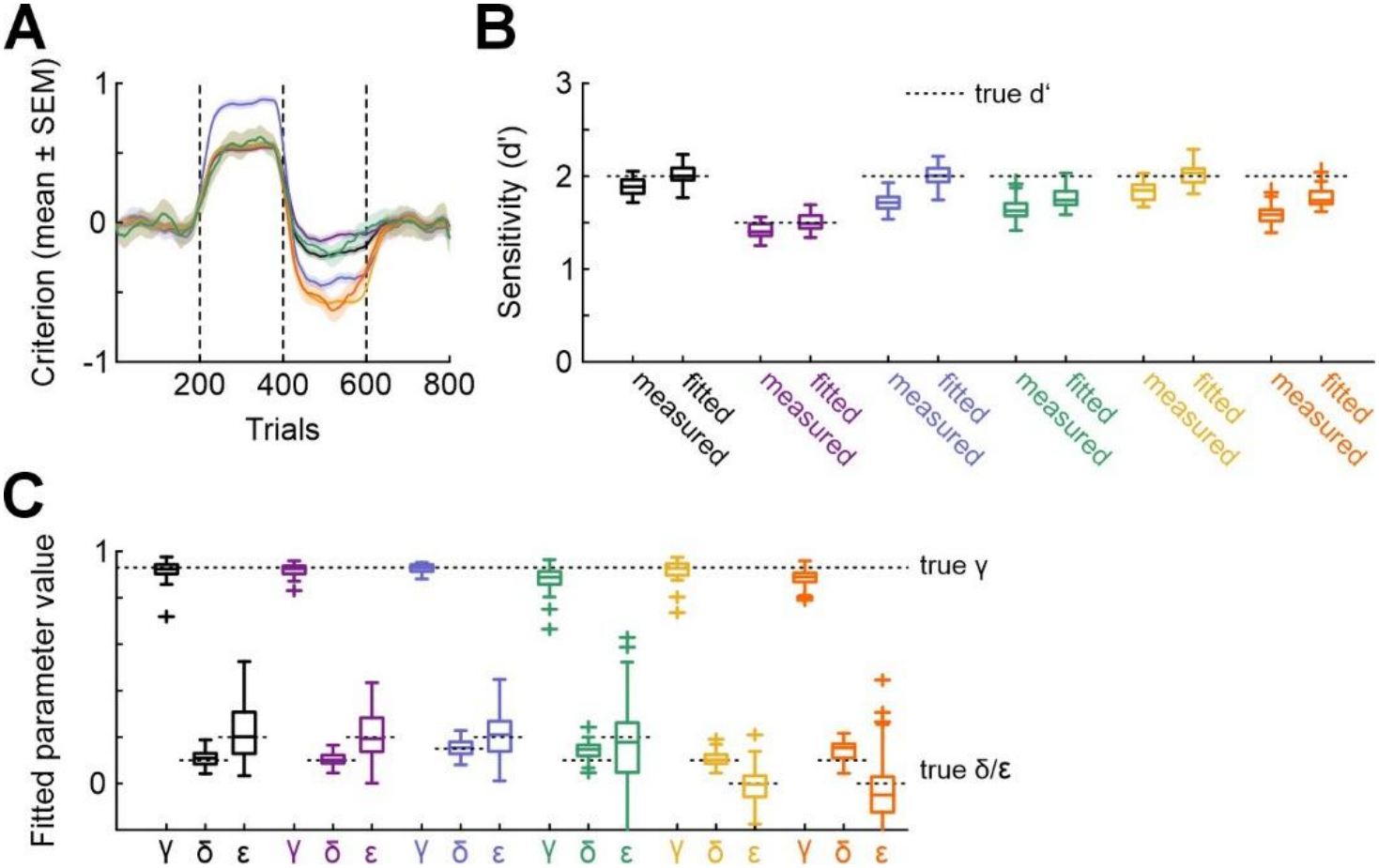
Forward model simulations for Experiment 3B, showing all six model versions illustrated in Figure 7B. A) Criterion trajectory (mean ± SEM). B) Measured and fitted d’. C) Fitted parameters γ, δ, and ε. Conventions as in Figure 7C–H.

